# GeneStructor: Application of protein structural modelling and machine learning for refining gene structures

**DOI:** 10.64898/2026.12.15.773676

**Authors:** Eshan Sharma, Shahram Mesdaghi, Tomoko Hirozane-Kishikawa, Yoshihiro Kawahara, Takeshi Itoh, Alexander Rothwell, Emily J Johnson, Ari Sadanandom, Daniel J Rigden, Andrew R Jones

## Abstract

Accurate prediction of gene structure within genomes has progressed incrementally through the incorporation of multiple signals, including DNA motifs, protein orthology, and transcriptomics evidence. State-of-the-art automated gene finding software is still error prone, particularly in terms of picking the most likely gene model out of a panel of predicted alternatives at a given locus. Protein structures are well conserved across kingdoms and with the advent of AI-driven structure modelling at scale, offers the opportunity for a new angle on gene finding.

Here, we use the protein structure plausibility and its evolutionary conservation (folded structure & structure search) alongside sequence derived metrics and machine learning to create a framework called ‘GeneStructor’ to rank isoforms arising at a gene locus. GeneStructor uses a machine learning classifier trained on AlphaFold-derived protein structure and protein sequence-based metrics of manually curated and validated genes in Asian rice (*Oryza sativa L.*). Despite several groups performing both automated and manual annotation of the rice genome, there remains in widespread circulation many different (and incorrect) gene models at any given locus from different sources.

We show two implementations of GeneStructor, first using AlphaFold 2 on core rice genes (conserved in the rice pan-genome) and a faster method using Protenix-Mini on over 110k non-redundant proteins covering all possible gene loci. We demonstrate through alignment with experimentally determined protein structures, how better ranked isoforms have more accurate gene structure that would have been missed by a focus only on transcriptomic data. The top ranked gene models will be updated as AI-assisted curation in the next Rice Annotation Project Database (RAP-DB) release, thus demonstrating the utility of the method for improving genome curation activities.

## Background

The International Rice Genome Sequencing Project (IRGSP-RefSeq) on *Orzya sativa* cv. Nipponbare genome, initially “completed” in 2005, has long served as a high-quality reference genome for Asian rice research. Multiple groups have generated gene models for the IRGSP-RefSeq using gene finding software, but two main sources are widely used: the Rice Annotation Project database (RAP-DB) and Rice Genome Annotation Project (RGAP) currently hosted at University of Georgia (UGA) [1–3]. These two databases have been crucial resources for rice functional genomics research

The field is now also moving towards building pan-genome resources with many rice genomes being sequenced to a high quality [4–6]. However, most functional genomics work in rice, including QTL mapping, GWAS, transcriptomics, proteomics and many others, depends heavily on the Nipponbare genome reference, and often work on the assumption that the gene models (either derived from RAP-DB or RGAP) are largely correct i.e. have the correct predicted exons and introns, start codon, and untranslated regions, and thus also the correct protein sequence.

Considering the IRGSP-RefSeq at each gene locus, there are multiple gene models (transcripts), available from different databases, which most likely represent uncertainty in the true coding sequence rather than true biological alternative splicing products, although the latter may also exist. RAP-DB has been manually curating gene models in rice based on their characterisation in peer-reviewed publications and attaching functional information to these curated genes [2]. RGAP (formerly MSU/TIGR) gene models have been frozen now since 2011, but still remain in widespread usage, since they contain some genes missed in the RAP-DB set, and sometimes have superior prediction of the correct gene model. Gramene also previously generated a new set of annotations for the Nipponbare genome (called OsNip_ models) as part of an effort to perform consistent annotation of the Rice Population Reference Panel (RPRP )16 high quality rice genomes [7]. The newly generated OsNip set were based on long read transcriptome sequencing (ISO-Seq), which has potential to capture full length mRNA molecules, and thus could suggest further refinements to existing gene models.

Considering gene models from RAP-DB, RGAP and Gramene sets, there remains much ambiguity in the correct gene model at any given locus (i.e.55.2% of protein coding loci have more than 1 predicted transcripts), and new methods are required for ranking them and providing strong supporting evidence for picking the “best” gene model and clearly communicating this to users of a given resource.

The ability to generate high quality protein structures through approaches like AlphaFold2 (AF2) [8] opens up new possibilities for scoring or ranking the plausibility of a given translated product based on the quality of the protein structural model, as recently demonstrated by our team [9]. Predicted protein structures can also be searched against experimentally characterized structures in the PDB, using tools like FoldSeek (FS) [10]. Such methods may be able to complement or outperform sequence-similarity based detection of homology, since structures evolve slower than sequences [11].

Other groups have also trained deep learning tools, like PSAURON (Protein Sequence Assessment Using a Reference ORF Network ) [12] to recognize whether a given predicted protein sequence is “protein-like”, giving discriminatory ability for recognizing true from false coding regions.

Tools such as AlphaFold, FoldSeek, PSAURON, alongside more traditional domain finding software like InterProScan thus have under-explored potential for assisting in ranking and scoring gene models and identifying the best protein isoform(s) to represent a gene.

Here, we present a framework and workflow to rank protein isoforms on basis of their structure, evolutionary structural conservation, protein-sequence plausibility and protein domains. We show how using machine learning (ML) various gene models and isoforms can be ranked from best to worse based on the features derived from their sequence and protein structure, implemented for the rice reference genome.

## Results

Our primary goal of this work was to collate different gene models available from multiple sources (RAP-DB, RGAP, Gramene) [2,3,13] and rank those derived from the same locus. As a first step, we took the genomic coordinates (in gff3 format) for the three available gene model sets and merged the models (transcripts), assigning them to the same parent gene feature where they overlap (for details of exact algorithm see Methods). The merging process created 156,155 transcripts/gene models (RAP-DB: 44,834, Gramene 44,983, RGAP: 66,153) for 68,915 parent genes - 37,863 genes sourced from RAP-DB; 10,352 sourced from Gramene that did not overlap a RAP-DB gene; 20,515 sourced from RGAP that did not overlap either (Additional data 1). The larger RGAP counts are attributable to predicted transposable elements that remain part of the RGAP gene prediction set, which can be removed based on a classification available from the RGAP website. Overall, 36,362 genes have transcripts from at least two sources and 25,337 genes have transcripts from three source databases (Fig. 1a). 68% of these genes (with transcripts from at least 2 sources) show a difference in protein sequence length and an incomplete multiple sequence alignment (MSA) among the transcripts of same gene (Supplementary figures; Fig. S1A, B).

**Fig. 1.**
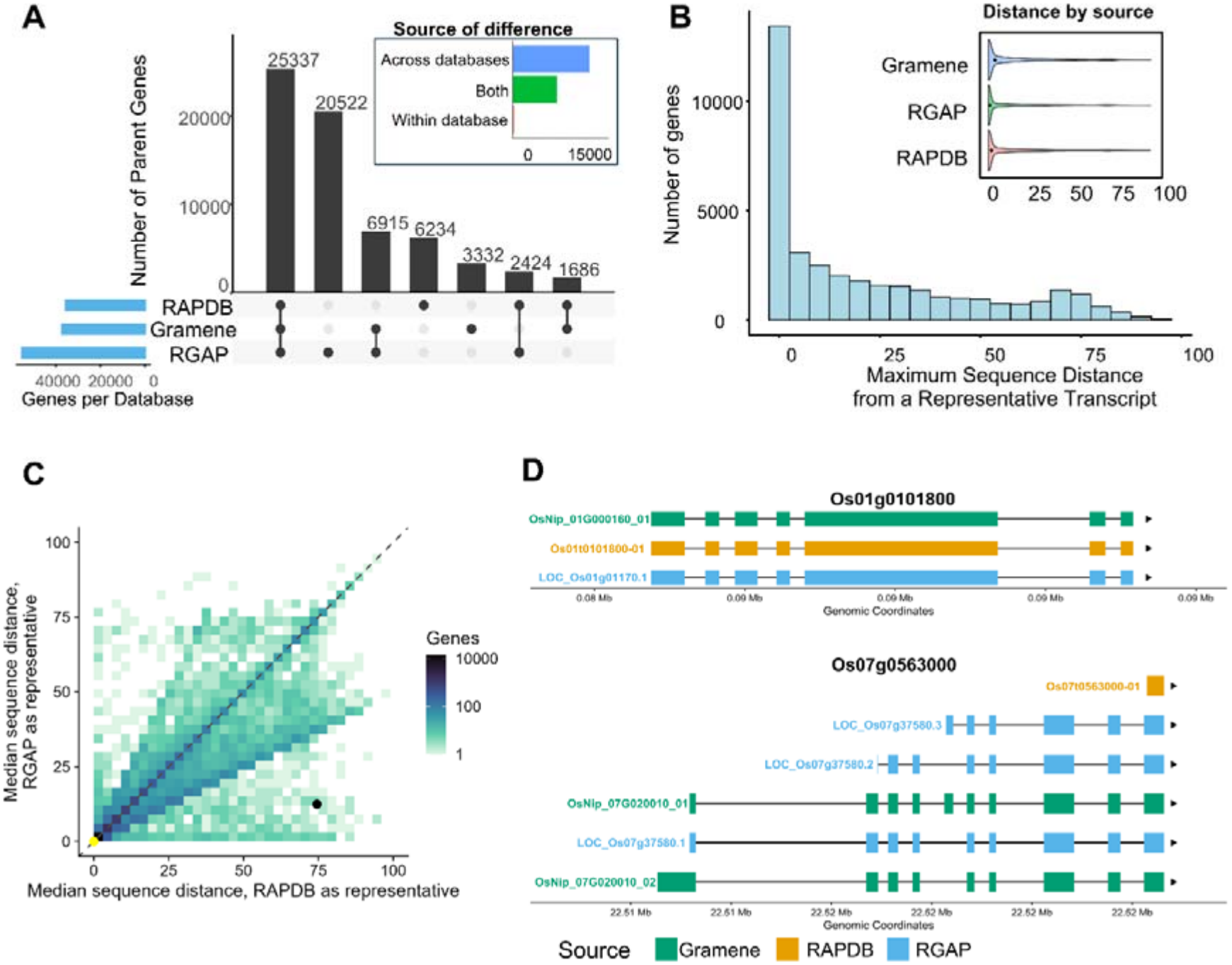
Comparison of transcripts from different databases. A) Plot shows the number of parent genes with different set of transcripts arising from three Nipponbare annotations (RAP-DB, RGAP and Gramene). The inset shows the counts of parent genes with multiple transcripts that have a different sequence and whether that sequence difference originate from the same source databases or from across databases). B) Maximum sequence distance per gene from a representative transcript is shown on the X-axis and counts of such genes on Y-axis. The inset shows distribution of sequence distances from the database with the median sequence distance shown by a black dot. C) Median sequence distance using a representative transcript for pairwise comparisons among RGAP vs RAP-DB are plotted as bins. The colour bar shows gene counts on a log scale. Two example genes and the median distance from database specific representative transcript is shown as black (Os07g0563000) and yellow (Os01g0101800) points. D) Gene models from above mentioned gene loci, one with matching gene models (Os01g0101800) and another with large variations in gene models from three annotations (Os07g0563000).

Across the merged annotation set, 24,945 gene loci have more than one protein isoform which is 37.54% of total merged genes and 67.97% of all multi transcript genes. Among these multi-transcript genes, 62.9% gene loci have protein isoforms that differ only between source databases, and 36.4% loci have isoforms that differ both within and between databases, and only 0.72% have isoforms that differ only within a single database (Fig. 1A). Pairwise comparison of isoforms with non-identical sequences at multi transcript gene loci showed that 77.2% cases of non-identical sequences arise due to different source databases compared to 22.8% from the same source. To simplify the comparison, we assigned the longest gene model from each database as a ‘representative’ transcript at every gene locus to resemble what a user is likely to do when choosing a transcript among multiple transcripts of a database. We compared among these representative transcripts and found that only 48% transcripts have a match from a different source; the rest differ in their sequence identity as well as gene structure which translate into different protein isoforms (Fig. 1B, Fig. S1C, D, Additional data 2). Two examples are shown in Fig. 1C, D and Fig. S1E, one of the parent gene Os01g0101800 with 100% identity across all three representative gene models and another of parent gene Os07g0563000 with variations in representative gene models arising from different databases using different gene finding algorithms. For Os07g0563000, the median sequence distance (d; d = 100 - % identity) between representative proteins is higher (d=74.5) when a RAP-DB transcript is used as a representative compared to a Gramene transcript (d=20.8) or RGAP transcript (d=12.2) (Fig. 1C, S1E). Such median sequence distances between representative proteins differ by >10% for 5,901 genes across the three rice databases. For genes such as Os01g0101800, where the representative transcripts are identical across databases (d=0), downstream analyses such as ortholog inference are unaffected by which database is used. In contrast, for genes like Os07g0563000 with non-identical representative transcripts across databases, the inferred sequence divergence and orthology may be influenced by the isoform and database choice. Thus, for a considerable proportion of rice genes, the estimates of sequence divergence and potentially orthology assignments, can be guided by the choice of isoform and source database.

Previously, for assessment of the quality evaluation of protein-coding gene annotation across plant and animal genomes, Sommer *et. al.,* assessed rice proteome using their PSAURON tool with UniProt rice proteins as the source data. PSAURON scores the protein coding potential of a given model on a 0 to 1 scale, with a score >0.5 taken to be indicative that a protein has positive coding potential. They found that only 73.8% rice proteins score above 0.5 [12]. We used PSAURON to assess rice proteins from three sources (RAP-DB, RGAP and Gramene) and we find that the mean In-frame score of proteins for individual databases is variable 0.77-0.82 with 77.8%-85% proteins scoring above 0.5 (Table S1). However, with a higher score threshold of > 0.9 (maximum score per gene), the proportion of proteins is much lower in rice (66.1%-70.8%) compared to Arabidopsis (87%). Inclusion of genes that have been labelled as containing TE further reduces this proportion of good protein coding gene models to 60.2% in the merged GFF. Overall, all these observations indicate that the rice proteome is likely populated with contradictory and faulty gene models that impact downstream functional characterisation of genes and therefore, needs improvement.

Our group has previously demonstrated that the use of protein structure modelling and search tools (AlphaFold and FoldSeek) contain excellent signal for discriminating high-quality curated gene models from lower quality automated annotation [9]. In that work, three sets of manually curated genes - one from a eukaryotic parasite (*Toxoplasma gondii*) and two from fungal pathogens (*Aspergillus fumigatus* and *Fusarium graminearum*) were used as a gold standard, compared to earlier versions of gene models created by automated gene finding pipelines. The analysis demonstrated that the total count of high pLDDT (>80) residues in AlphaFold models, in combination with a FoldSeek Bitscore, and the total length of domains found by InterProScan, gave a strong signal for differentiating (manually improved) gene models from previous automated prediction. That work only combined scores in a simplistic additive manner and did not demonstrate the application of the work beyond those three eukaryotic pathogen species. Here, we apply the approach to the long-standing problem of rice gene model curation, using a ML framework for combining scores optimally from those three tools (AlphaFold [8], FoldSeek [10] and InterProScan [14]), and adding in a score from PSAURON [12]. Various steps of this ‘GeneStructor’ framework showing ML model generation, evaluation and application on rice gene annotations are diagrammatically shown in Fig. 2.

**Fig. 2.**
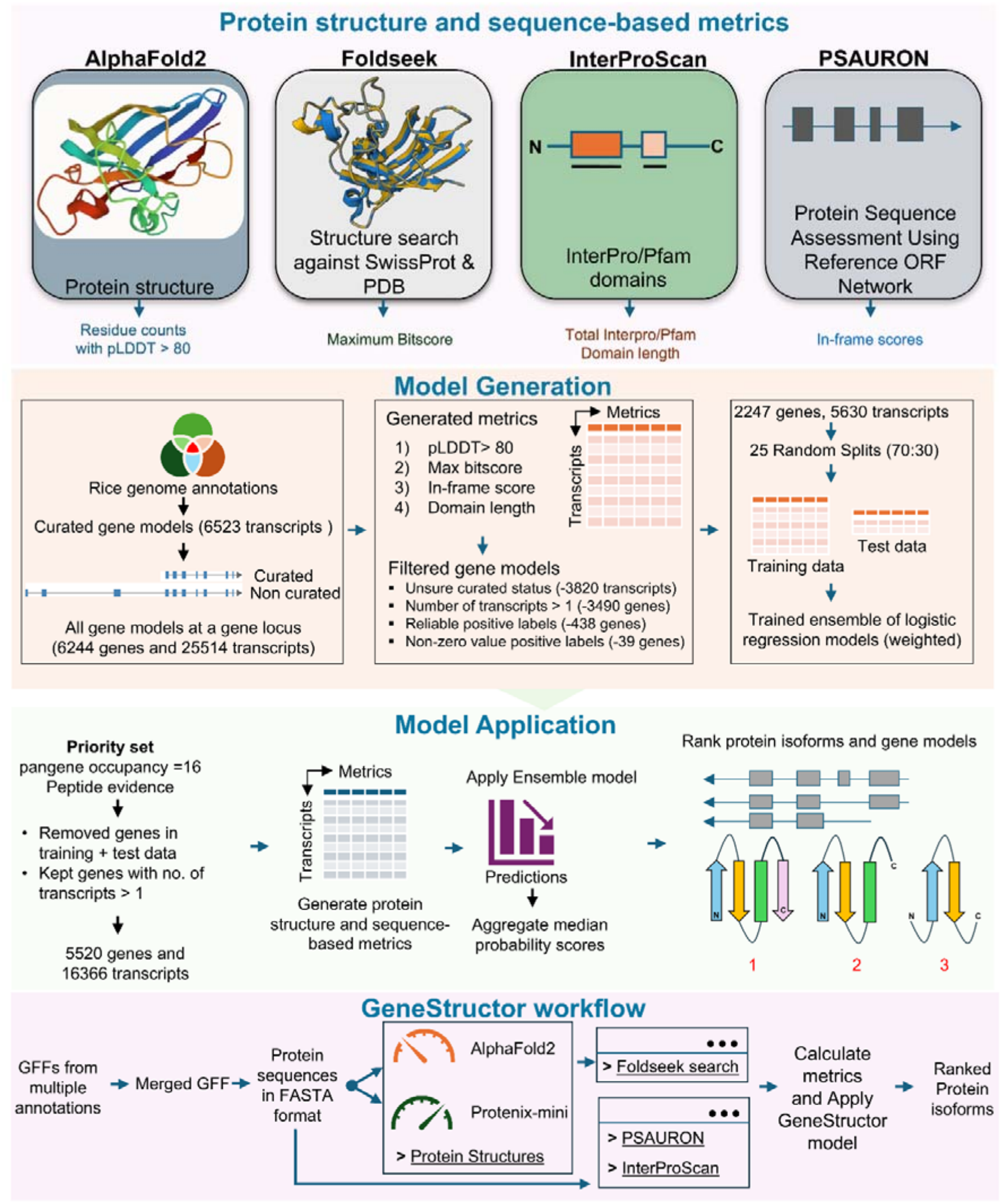
Diagrammatic representation showing overview of framework to rank the gene models based on their protein sequence and structure.

### Structural assessment of manually curated genes

We first defined a set of gene models likely to be correct, to use as a “true” set for training a ML classifier. For this we used a gene set from RAP-DB that are classed as structurally validated or curated genes (CGs), totalling 6,523 gene models for 6,244 gene loci. Based on these CG gene loci, 14,351 non-redundant gene models were identified in the merged Nipponbare annotations.

As a check, we explored whether gene models that have been curated, have a higher sequence completeness and produce better quality protein structures over those that have not been manually curated. Therefore, in this initial dataset (DF1), we assigned labels to each transcript at CG loci as either CT (curated transcript or >= 98% sequence identity to it), unsure (80% >= sequence identity =< 98%) or NCT (Non-curated transcript, sequence identity < 80%). We next explored various metrics using four tools: AlphaFold2, FoldSeek, InterProScan and PSAURON to differentiate curated transcripts (CT) and non-curated transcripts (NCT) at the CG loci of DF1 set (Fig. S3). Transcripts that were labelled unsure were removed from further model development. All the metrics used for the comparison showed a significant difference between CTs and NCTs with CTs outscoring NCTs across structure and sequence-based metrics (Fig. S3, Table S2).

For a balanced comparison, we refined DF1 set to retain only genes represented by more than one distinct transcript (filtering out 3,490 genes from this set). This dataset (DF2) of 2,754 genes was further filtered to remove genes with unreliable labels arising from multiple CTs or poor structure prediction (see Methods). This was aided by calculation of a max-abs cumulative score per gene using one metric from each of the four tools - pLDDT-80, maximum Bitscore, total domain length and in-frame score and then filtering based on it (details in Methods). The resulting final set (DF7) had 2,247 genes and 5,630 transcripts (3,617 labelled curated and 2,013 labelled non-curated). In terms of metrics, overall, all the metrics in this dataset showed a significant difference between CT and NCTs and most of them showed a better ROC/AUC value compared to the dataset DF1 (Table S2).

Exploring the FoldSeek results from this final set (DF7) demonstrated that 86.5% CTs and 55.8% NCTs have protein structures that significantly match an experimentally determined structure in PDB (97.7% and 75.2% to AF2 models of SwissProt sequences). Further, 93.6% structures from CTs have their top hit in plants (kingdom Viridiplantae) from a FoldSeek search against SwissProt compared to 72.4% structures from NCTs (Fig. S4). Importantly, 24.8% structures from NCTs got no hit in SwissProt structures compared to only 2.3% from CTs. Therefore, protein structures inferred from curated gene models have a greater likelihood of finding their best structural homolog among protein structures from plant kingdom.

Across various metrics for structure assessment using AF2 that show a significant difference between CTs and NCTs, we find pLDDT-80 as the most significant compared to Mean pLDDT and pTM scores (p-value from T-test and Wilcoxon test; AUC value from ROC curve in Table S2). This is in agreement with our previous study where pLDDT-80 appears as a stronger discriminator between the two classes as compared to pTM or mean pLDDT [9]. A higher pLDDT-80 count for curated models, supports a more confidently predicted ordered region in the structure (Fig. 3A). In this dataset the median ±IQR scores of pLDDT-80 (374 ± 365 from CTs over 122 ± 188 from NCTs) indicate better quality protein structures generated from CTs. Among metrics from FoldSeek, e-value and Bitscore were the most significant compared to other metrics. The maximum Bitscore (1806 ± 1909 from CTs over 526 ± 1022 ) from NCTs indicate stronger structural conservation relative to known proteins in CTs. Since both Bitscore and negative log scaled e-value are highly correlated, Bitscore was previously identified as a more reliable differentiator between gene models and thus selected over e-value as a predictor for the ML pipeline [9]. On the sequence side, curated gene-models have significantly larger InterPro/Pfam domain length (444 ± 478 from CTs over 164 ± 210 from NCTs) and show better sequence/domain completeness. Among CTs, 94.6% of transcripts have a PSAURON in-frame score of >0.9 compared to 77.9% NCT transcripts. Only 4.5% and 0.8% CTs have an in-frame score between 0.5-0.9 and < 0.1 compared to 12.5% and 9.5% NCTs confirming a better protein coding sequence in CTs. These results demonstrate that the quality of protein sequence and folded structures from different transcripts at a single gene locus can likely be distinguished relatively well from these four metrics alone and thus can be used for training a ML classifier.

**Fig. 3.**
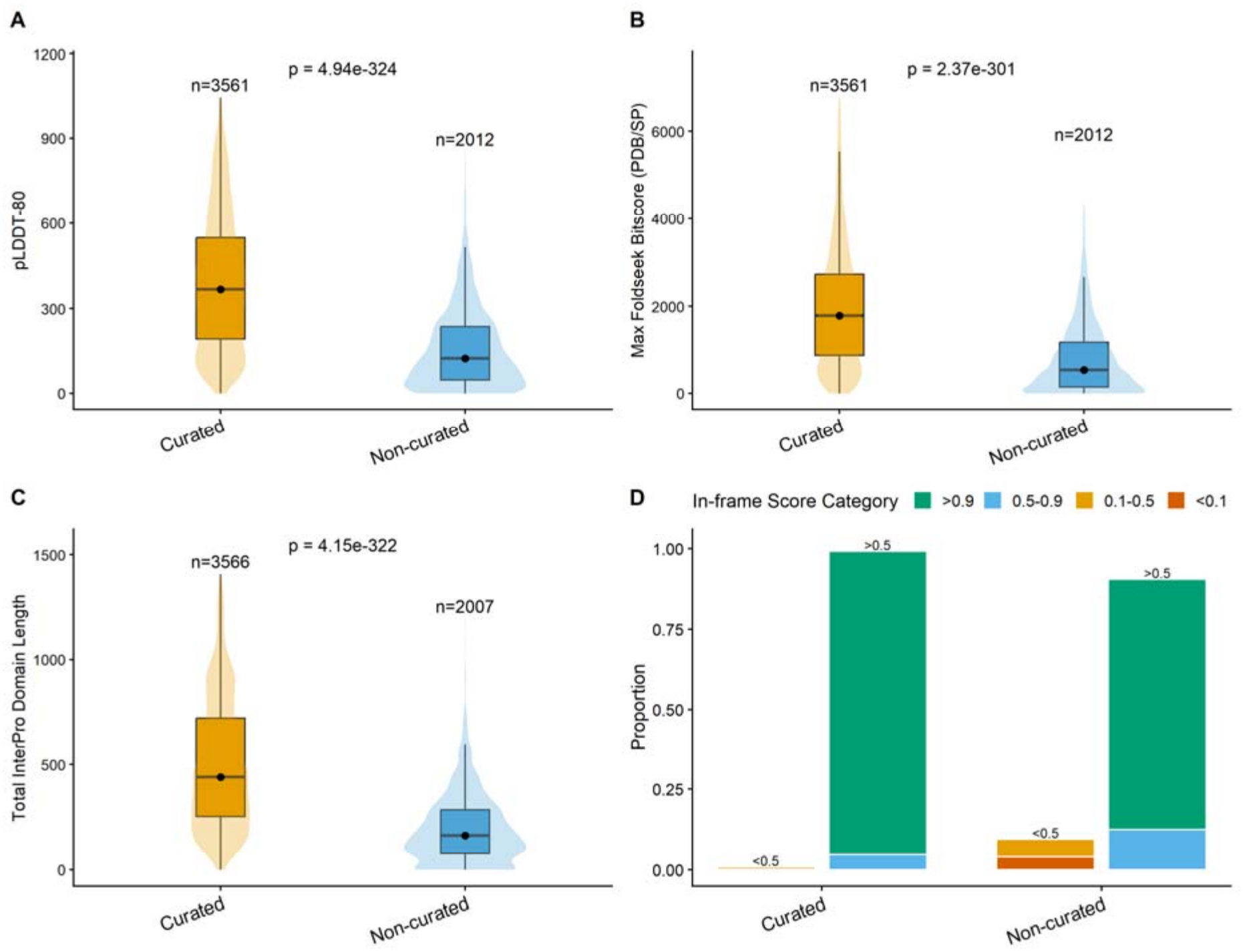
Comparison between folded protein structures encoded by curated transcripts CTs and non-curated transcripts (NCTs) on structural, structure conservation and sequence-based metrics. The plots show values between 1^st^ and 99^th^ percentile. The significance of difference between curated and non-curated gene model is shown by the T-test P-value.

### Building a classifier ML model

An ideal ML classifier should be able to assess and distinguish competing gene models from a given gene locus and be interpretable. Therefore, for an optimal comparison and to build a good binary classifier, we focussed on the curated and non-curated category of transcripts in the final dataset with the four metrics (one metric from each tool) as predictors in the model. Other metrics were dropped due to high correlation among them in differentiation of same parameter such as protein structure or structural conservation (Fig. S5A). We further explored the relationship amongst these four metrics (Fig. S5B). Reasonable correlations were still observed between pLDDT-80 and total domain length (InterProScan; r² = 0.71) and between pLDDT-80 and Bitscore (FoldSeek; r² = 0.64), but they clearly also complement each other.

We used the final dataset to train logistic regression (LR) models and random forest models. Each logistic regression model is trained on a different 70:30 gene-level split. Inverse-proportional class weights are used to address class imbalance. Aggregated median probability value across all the models is used as the final prediction score for ranking.

The ensemble of LR models achieved a median ROC AUC = 0.82, PR AUC = 0.89, and F1 score = 0.80 with ∼ 90% (mean 89.5 ± 3.9) curated gene models ranked as 1 in the test data (Fig. 4A-D, Fig. S6). In the test data, transcripts that are respectively ranked 1 and 2 show a median probability difference of 0.13 (Fig. 4C). Partial dependency profile analysis using simulated data showed that the ensemble of regression model makes predictions following expected distributions, such as higher probability for higher pLDDT-80, Bitscore, in-frame score and total domain length (Fig. S7). Further in the LR models, among all variables, total_domain_length shows the highest importance value (0.71 ± 0.13) followed by pLDDT-80, Bitscore and in-frame score (Fig. 4E).

**Fig. 4.**
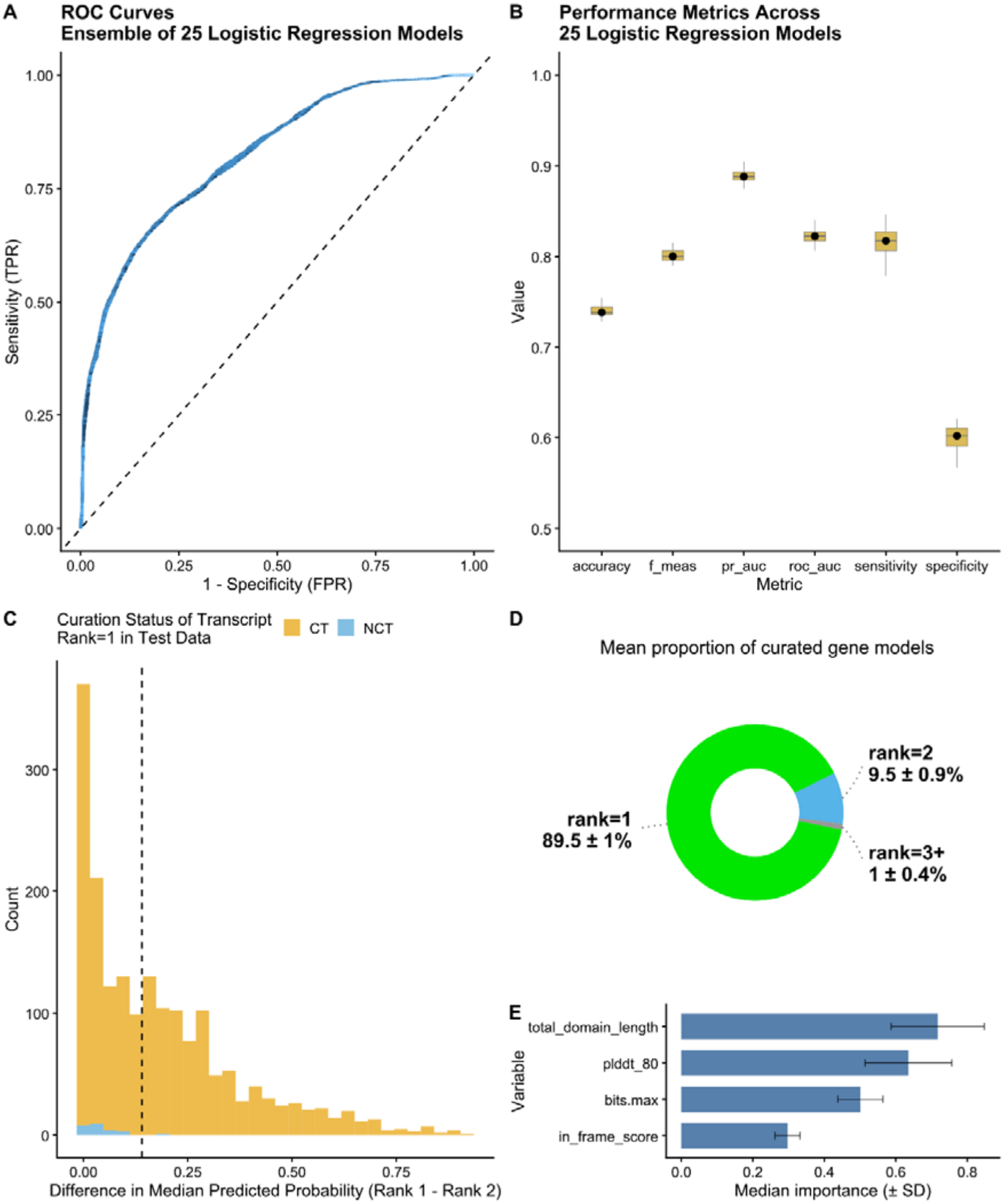
Evaluation metrics of ensemble logistic regression classifier. A) ROC curves from 25 logistic regression models. B) Multiple metric values showing quality of the classifier model. C) Distribution of difference between gene model rank=1 and rank=2 and coloured by the curation status of the transcripts in test data. The vertical line shows median difference between the two ranked transcripts. D) Mean proportion of curated transcripts assigned different ranks. E) Median importance values assigned to each predictor across all 25 regression models.

In contrast, a random forest model showed ROC AUC = 0.950, PR AUC = 0.970 and F1 = 0.912 (Fig. S8A, B). Despite better metrics, RF model shows evidence of overfitting to exact pattern and values of CTs vs NCTs for each metric of the training data (Fig. S8C-F). RF model does not offer a simpler explanation of the decisions based on some sparsity in training data across the full range of scores for each input variable whereas LR models are more interpretable and likely more stable for scenarios beyond rice gene models. Hence, we proceeded with the ensemble of logistic regression models for further analyses.

### Evaluation on core rice proteins

For gene model curation in rice, we focussed our attention on the highest priority genes (Priority 1/P1 set), defined as those that are core in the pan-genome [6] and with evidence that a translated product could be detected by proteomics [15]), totalling 9,431 genes. The transcripts in this P1 set were modelled into the folded structures as per the pipeline using AF2 followed by a FoldSeek search, InterProScan and PSAURON to generate the metrics required for GeneStructor.

Genes already included in any of the training data were excluded from this set to ensure predictions were made only on completely unseen genes. Further filtering excluded 2,983 genes with identical protein sequence, and 4 very long transcripts with unmodelled structures. The ensemble model was thus applied to this ‘evaluation set’ of 16,366 proteins (from 25,449 gene models across databases with some that only differ in UTRs) and 5,520 genes (Additional data 3, Fig. S9).

Among all transcripts, 3,501/7,900 RAP-DB (44.3%), 4,730 / 9,314 RGAP (50.8%) and 3,470/8,239 (42.1%) Gramene proteins were identified as rank one (including ties) indicating no single database captures the best gene model/transcript at a gene locus (Fig. 5A).

**Fig. 5.**
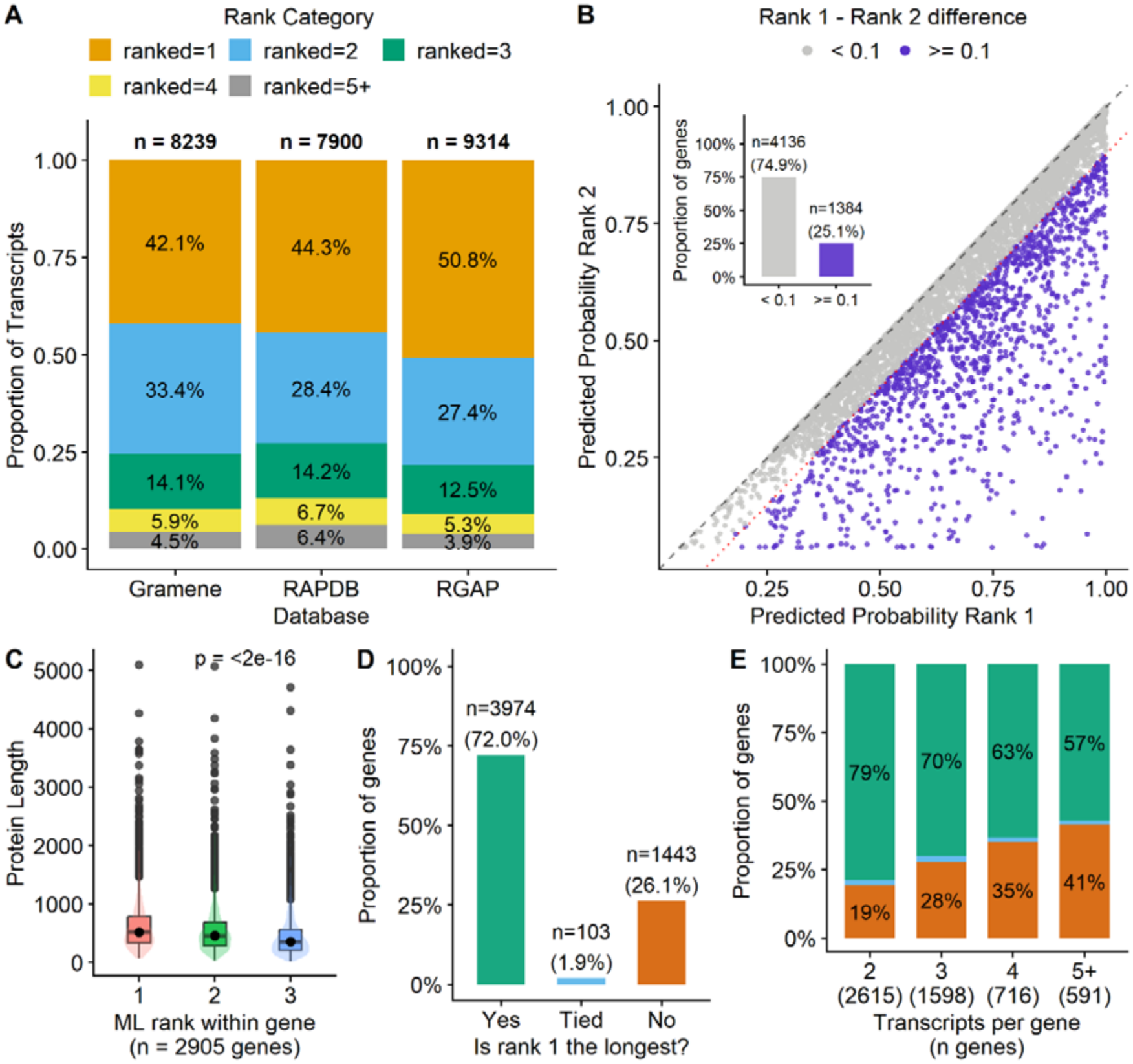
Evaluation of classifier on core rice proteins across pan-genome. A) Proportions of structures from three annotations and their respective ranks in the evaluation set. B) the plot shows genes where gene model ranked 1 differs from gene model ranked 2 by a probability score > 0.1. The genes with small differences (< 0.1) and larger difference (> 0.1) are coloured grey and blue, respectively. The number and proportion of genes in each category is shown in inset. C) Comparison of protein sequence length of structures ranked 1, 2 or 3 in the same gene of the evaluation set. The caption shows P-value from ANOVA. D) Plot showing whether the protein structure ranked 1 in the evaluation set has the longest sequence or not. E) The plot shows changes in proportion of gene models that are longest and ranked 1(green colour) across genes with varying number of transcripts at a gene locus. The proportions with rank 1 tied longest are shown in blue and Rank 1 not longest are shown in red colour.

Within this evaluation set, 4,136 genes had a score difference of <0.1 between first and second ranked isoform i.e. only small difference in protein structure between the two isoforms whereas 1,384 genes had a prediction score difference > 0.1 between isoforms ranked one and two, classifier indicating presence of isoforms with considerable structural differences at these gene loci and a higher priority target for curation (Fig. 5B).

In the absence of other metrics, it is typical for gene model annotators to assign the longest transcript as preferred. In 2,905 genes where at least three non-redundant transcripts are present at one gene locus and are ranked differently, there is a significant difference in the median protein length (Fig. 5C). In the full evaluation set where every gene has at least two transcripts, in 72.0% cases (3,974 genes) the gene model ranked first has the longest protein sequence whereas in 26.1% cases (1,443 genes), the gene model ranked 1 is not the longest out of all transcripts at the gene locus with 1.8% cases of a tie at rank 1(Fig. 5D). However, the share of genes where rank 1 is not the longest rises from 19% for genes with two transcripts to 28% (three), 35% (four) and 41% (five or more transcripts) indicating that the model is not just picking the longest isoform, more isoforms simply give it more alternatives (Fig. 5E).

### Identification of false positive gene models

In the merged GFF with gene models from multiple rice databases, RAP-DB has a higher proportion of gene models that have protein sequence < 500 aa compared to other two databases (Fig. S10A). In contrast, the Gramene set has a much higher proportion of gene models with protein sequence > 1000 aa and a higher median length compared to other two databases, which is not surprising given that these gene models are based on long read sequencing data (Fig. S10B, C). We identified 530 cases of overlapping gene models in the merged GFF where a gene model overlaps several other genes, often from other databases. We find 55 such merged genes in the evaluation set and identify 74.5% (41/55) genes where the longest gene model is ranked 1. BLASTP [16,17] search within UniProtKB SwissProt indicated that 7 out of 55 genes could have a potentially merged gene model as they hit to two separate proteins rather than a single known protein (Additional data 4).

These results show that the classifier frequently ranks long models first; however, GeneStructor is not tuned perfectly for differentiating one long gene versus two merged genes, especially if they form two well folded structures with recognizable domains. A BLASTP search done above would also miss such merged gene models if the significant hits are majorly to a single protein that has better query coverage. Therefore, to identify false positives particularly in very long models, we collated sets of InterPro domains known to co-occur in proteins from five other species with good annotations: Mouse (*Mus musculus*), human (*Homo sapiens)*, *A. thaliana*, Yeast (*Saccharomyces cerevisiae* ) and *C*. *elegans*(Fig. S11A). Using this as a reference, we identified gene models in the Nipponbare merged annotations that have InterPro domains not known to co-occur within the same protein indicating possibly a falsely merged gene model. While not a definitive criterion particularly with presence of species-specific domains, this may be used to identity a long gene model that has been ranked=1 but is likely a putative false positive. For example, in the genes Os09g0531800, Os03g0839100, and Os09g0401300, the long gene models LOC_Os09g36180.1, OsNip_03G041250_02 and LOC_Os09g23650.1 are most probably falsely merged gene models based on combined evidence from SwissProt BLAST and chimeric InterPro domains (Fig. S12). These gene models were removed from further evaluation.

### Case studies

Examples that demonstrate feasibility of the approach are provided in Fig. 6. In the Gene Os01g0695700, multiple gene models have been ranked by the classifier with Os01t0695700-00 and OsNip_01G029720_01 ranked as 1 and 2, respectively. Alignment of the folded structures for these two with the respective FoldSeek target hits in PDB database (5koy-assembly2_B, lowest e-value) showed that the extra exon in Os01t0695700-00 generates an alpha-helix that aligns well with the target protein structure[18]. Whereas in OsNip_01G029720_01, due to the missing exon and thus the part of structure with an alpha-helix, a portion of target protein structure stays unaligned. Thus, Os01t0695700-00 should be the best ranked protein for Os01g0695700. Similarly, in genes Os05g0127200, Os07g0645100 and Os06g0113150, the top ranked protein isoform from one database shows much better and near-complete alignment with known experimentally determined protein structures whereas an isoform arising from a gene model of other database only partly overlaps the same known structure indicating an incomplete gene structure. Notably, RAP-DB Os07g0645100 is predicted to code for Phosphatidylinositol 3- and 4-kinase; however, the predicted protein from current RAP-DB gene model (Os07t0645100-01) only partially aligns with the structure of the Yeast NuA4 Histone Acetyltransferase Complex whereas the top ranked protein isoform encoded by OsNip_07G025880_01 shows near complete alignment with the above-mentioned structure (PDB: 8esc-assembly1). Thus, the gene loci Os07g0645100 and Os07g0645200 should be merged into one Os07g0645100 with OsNip_07G025880_01 as the preferred transcript at this locus. Similarly, at Os06g0113150 locus predicted to code for OsGSL1, OsNip_06G000900_01 should be the preferred transcript as its protein structure shows near complete alignment with *Arabidopsis* Callose synthase 10 (AF-Q9SJM0-F1-model_v6) and much better alignment with yeast 1,3-beta-glucan synthase (8jzn-assembly1_A) compared to its isoform structure encoded by Os06t0113150-00. In addition, there are no InterPro domains in both these unusually long gene models that are not known to co-occur together in a protein (Fig. S12). These results demonstrate the utility of GeneStructor approach in identifying correct and novel full-length proteins that would have missed out due to faulty gene model annotations.

**Fig. 6.**
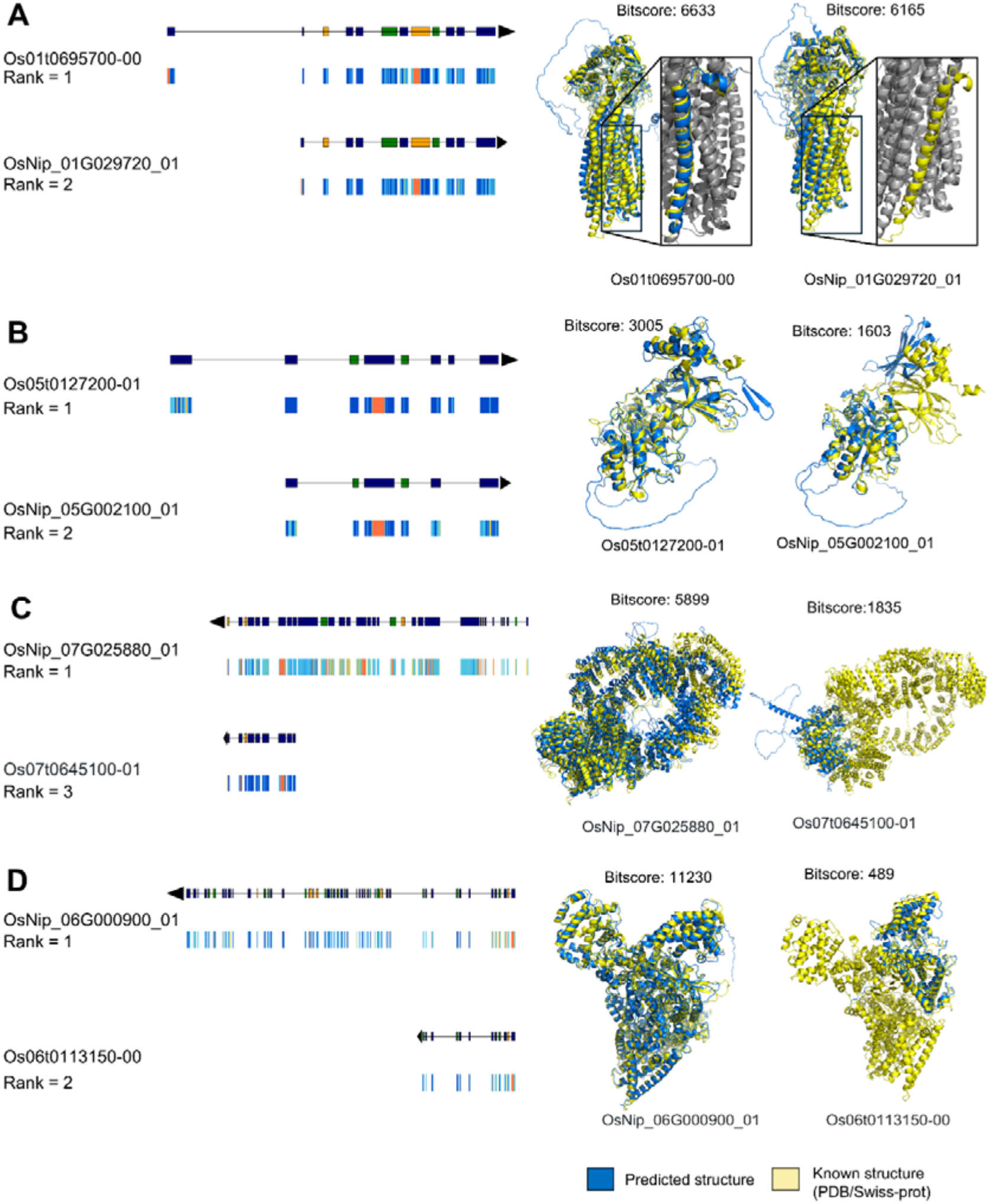
Representative examples showing gene models and their protein structures aligned with Experimentally determined structures. The plot in each panel shows gene models for Nipponbare merged gene ranked according to their protein structures by GeneStructor. The colored track (Blue to Red scale) below the gene model track shows the decreasing pLDDT value of each residue in the structure. The query rice protein is shown in blue and target hit is shown in yellow with respective Bitscore(maximum) from FoldSeek search to the known structure. The gene models with colored pLDDT track were made using gene_plotter (https://github.com/PGB-LIV/gene_plotter).

### Validation by manual curation

We further identified in this evaluation set, gene models that have best scores at each gene locus among various protein isoforms with a possibility to upgrade or nominate the best gene model at each gene locus. Since the curated transcripts were derived from RAP-DB as the source, we used the classifier to identify gene models that rank better or worse than the RAP-DB gene model in the evaluation set. We identify 13 genes with newer gene models (L1) that are scored “curated” by the classifier (pred score > 0.5) and are missing in existing RAP-DB annotations but present in other annotations. Further, we identify 21 RAP-DB gene models(L2) that rank better than the longest RAP-DB model, a criterion currently used to identify representative transcript. Based on GeneStructor analyses, 1,043 genes have a better ranked gene model than existing RAP-DB gene models (L3) and in 508 genes, RAP-DB gene model is better ranked than from the other two annotations (L4). Detailed results are available in supplementary information (Additional data 5).

These candidate gene models were manually assessed by a team at RAP-DB against evidence from RNAseq and NCBI RefSeq annotations, a time-consuming process. Overall, as an ongoing effort, currently 392 genes have been manually checked against RNAseq alignment evidence for gene structure and those accepted on this basis will be updated in the next RAP-DB release. The rest of the models will be assessed in the future, as manual curation is exceptionally time-consuming.

Among these genes, all L1 newer models and 17 out of 21 in L2 category best ranked gene models have been accepted to be updated. Among L3 category, 225 best ranked gene models were accepted based on RNAseq evidence. Those that are not accepted, 81 were “unsupported by RNAseq evidence” (R1) and 52 were identified as possibly chimeric or merged gene models (R2) by the RAP-DB. Re-examining these with FoldSeek, we found that 50 of the 52 are likely chimeric, whereas only 6 of the 81 RNA-seq unsupported models appear to be merged, and in only 4 does the rank-2 model have better structural support. Thus, most of these 81 (R2) gene models “unsupported by RNAseq evidence” are rather supported by evidence from protein structure and its conservation.

### Alternative implementation of GeneStructor using Protenix-mini

Using AlphaFold2 predict high-quality protein structures is resource expensive and time consuming. We previously demonstrated that Protenix-mini scores can be faster and as useful as AF2 to distinguish between protein structures [9]. Protenix-mini uses a language model instead of time consuming MSA to model protein structures with slightly less accuracy than AF2 [19]. We previously also demonstrated that using a pLDDT_70 threshold from Protenix-mini (count of residues in the model with pLDDT above 70) is almost as discriminative as pLDDT_80 from AF2 for differentiating improved gene models. As such, we used Protenix-mini to structurally model all the non-redundant proteins from all three rice gene annotations. We used the GeneStructor workflow to rank all the proteins encoded by multiple transcripts from different databases at ∼68k gene loci (54,076 non-TE gene loci) in the merged GFF. The median probability scores showed good correlation against those ranked using AF2 to structurally model the P1 set of proteins. Comparison among both methods showed 94.7% genes had same set of transcripts ranked=1 by the AF2 pipeline (Fig. S13). Through the adoption of Protenix-mini, we were thus able to produce rankings for all rice loci. Among all the genes where at least two redundant isoforms were ranked, 7,399 genes (32.5%) show a difference > 0.1 between rank 1 and rank 2 protein isoform indicating a larger structural change compared to 15,399 genes with small structural change (Fig. S14A). Comparison of all genes excluding TE annotated gene loci showed only in 11,764 genes (21.9% of all non-TE genes), isoforms from all 3 databases together are ranked as the best whereas genes where isoforms from only a single database is ranked 1 varies from 16.2-20.3% (Fig. S14B). These results strongly confirm the comparisons made using protein sequence and structure that no single database has the best protein isoform that represents a gene locus and the best representatives come from a merged set.

## Discussion

Defining a gene locus in a eukaryotic genome is a challenging task, and automated gene finders even when supported by extensive RNASeq evidence frequently do not find the optimal gene structure [20]. An accurate set of gene models is not only important for experimental characterisation of genes but increasingly for identification of variants in a pan-genome context. In current context of rice, multiple gene models exist from different databases and when only a single database is used as a reference, the evolutionary inference can be misguided as the distance between sequences can differ depending on the reference chosen [21]. Further with the advances in deep learning-based methods for defining gene structure [22,23] as well as with better long-read sequencing-based full-length transcripts, many more gene models can be expected in future studies [24]. Long read sequencing coupled with short read sequencing would be the best way forward rather than one type alone as long read sequencing has lower throughput and accuracy than short reads [25,26]. In either case, the evidence of gene expression from transcriptome-based sequencing itself can be restricted to specific developmental stages or cell types. RNAseq studies already predict number of alternatively spliced isoforms at existing gene loci that can have different combinations of exon-introns than the existing reference. Accurate transcript-level quantification particularly from long read transcriptome sequencing can be problematic as it relies on accurate isoform annotations [25].

GeneStructor framework presented here is a helpful way to resolve the best full-length isoform and rank the other isoforms present at the gene locus including those predicted in RNAseq analysis. In addition, it can be helpful to validate unannotated isoforms that differ substantially from the parent reference isoform and collate them to build a unified reference proteome or pan-proteome for rice. A unified reference with information from multiple genomes or pan-genome needs collating multiple non-redundant transcripts to identify the best full-length gene models. This is important because most studies doing pan-genome analysis usually rely on one reference genome annotation, even for evolutionary inference and we have demonstrated in this study that based on their protein structures, no single reference for rice has best full-length gene models. It is also worth noting that software like OrthoFinder [27] are typically run on the longest isoform per gene, however we have shown here based on protein structure that the longest isoform may not represent the best gene structure (Fig. 5D).

Do long-read isoform detection tools overpredict novel isoforms? In rice, gene models that are apparently supported by iso-seq data include some very large gene models that appear as probable mergers of multiple nearby genes. When compared with other species, it is not unusual to have isoforms with such large total domain length in rice within a single protein sequence (Fig. S11A). Further, the majority of proteins in different species (including rice) with total InterPro domain length > 2000 aa show a PSAURON score > 0.5 indicating a gene model with good coding sequence integrity (Fig. S11B). Therefore, it may not be straightforward to call long models as faulty, however we still advice caution when comparing isoforms with very high domain length as they can be misleading, particularly in absence of structural evidence when aligned against experimentally validated proteins. Such cases require manual assessment such as check for presence of co-occurring protein domains and using BLAST search of protein sequence against SwissProt database to check if the long gene model has any hits to single known protein[28]. Additional manual assessment is still not confirmatory if such very large gene models are true or not. A read-through transcription could offer a biological explanation of such long merged gene models since this is limited to adjacent genes rather than chimera of two unrelated loci [29–31].

Some potential limitations arise from the nature of AI driven protein structure prediction especially protein language models (pLMs) as better ranked structures are likely to be more rigid, well-ordered structures compared to other genuine proteins that are more flexible i.e. have intrinsically disordered Regions (IDRs). The use of PSAURON is therefore important here as it assesses coding potential from sequence and can differentiate between sequences that have IDRs or are rather just spurious coding sequence. The choice is further dominated by the infrastructure and resources available for running protein structure prediction in bulk.

We developed the GeneStructor framework to be adaptable for any other species with a diverse set of transcripts or gene models. This can be implemented via development of pipelines through Nextflow or Snakemake that use GeneStructor and can be integrated as a downstream step in genome annotation pipelines or RNAseq analysis. This would aid classification of isoforms at a gene locus, based on their protein structure and sequence completeness for existing as well as newly sequenced genomes. In addition, GeneStructor can rank the impact of changes in exon-intron organisation on the protein structure and can thus be useful in functional characterisation of protein isoforms at a gene locus. However, gene models that differ by only a few amino acids could not be ranked by this method, as AlphaFold is not well validated to predict the effect of such amino acid changes [32]. These changes in structure are also hard to distinguish in a FoldSeek search and would not affect scoring of the total InterPro domain length. Bioinformatics tools that assess the functional effects of single amino acid variants(SAAVs) on proteins such as AlphaMissense [33] have been trained on human or other non-plant data sources and require tools fine-tuned for plant genomes to rank SAAVs to assess their impact on protein structure.

Despite the challenges raised by merged gene model annotations and limited number of experimentally validated rice protein structures, the findings based on GeneStructor that have also been validated by manual curation, provide a resource and methodology to define more accurate set of gene model structures.

## Methods

### Data Sources and Integration

To collate all the gene models from different Nipponbare annotations (RAP-DB: https://rapdb.dna.naro.go.jp; RGAP: https://rice.uga.edu/; Gramene: https://oryza.gramene.org/) at one gene locus, a merged GFF was created using RAP-DB as a primary reference. Gramene and RGAP gene models were assigned to the RAP-DB gene if gene from either of these databases overlaps at the same strand based on priority (Gramene as 2^nd^ and RGAP as 3^rd^ priority). If no overlap is found, a new Gramene gene model (starting with OsNip) or new RGAP gene model (starting with LOC) using original gene and transcripts ids was created. Unmapped and non-protein coding genes were excluded from analyses.

For curated set of genes, gene model data were derived from a curated set of rice (*Oryza sativa* ssp. *japonica* cv. Nipponbare) transcripts sourced from RAP-DB. Other non-curated transcripts at the same locus were identified from the Nipponbare merged GFF. The curated, structure-validated RAP-DB transcript models were used as the gold-standard positive set.

### Gene Model Labelling

Each transcript was assigned a label based on its relationship to the curated set. Transcripts that are themselves structure-validated i.e. curated by RAP-DB or have >= 98% maximum protein sequence identity to the curated model were labelled as ‘curated’ or CT. Those with sequence identity between 80% and 98% were labelled ‘unsure’ and those below 80% were labelled ‘non-curated’ or NCT. The ‘unsure’ class was excluded from model training.

### Pairwise sequence identity

Pairwise identity among protein sequences was calculated using pwalign package in R with BLOSUM62 as substitution matrix, gap opening and extension penalty of −3 and −0.5, respectively and PID4 as PID type [34]

### Generation of protein structural and sequence metrics

We structurally modelled the core set of rice proteins (also called a priority 1/P1 set) [6] and all proteins at curated gene loci arising from different databases and gene finding algorithms. All the AlphaFold2 folded structures were generated using ColabFold v1.5.2. Among the three folded structures per transcript, top ranked structure was taken forward for further analysis. The .json files for top ranked structures were parsed to obtain different metrics indicating structure quality like pTM, mean pLDDT and count of residues with pLDDT score > 50, 60, 70, 80 or 90. Proteins that could not be modelled into protein structure due to excessive length were excluded.

FoldSeek v9-427df8a ( https://github.com/steineggerlab/foldseek) was run as a singularity container on HPC system. FoldSeek search was conducted using easy-search module with the top ranked folded structure PDB file as query against pre-generated databases like PDB and AlphaFold-SwissProt. Top-most ranked target structure based on lowest e-value was used for FoldSeek metrics.

PSAURON v1.0.8 (https://github.com/salzberg-lab/PSAURON) was run on protein sequences as input derived from UniProt for multiple species. For rice, protein sequences were derived from various databases: RAP-DB, RGAP and Gramene. InterProScan was run as previously described [6]. Total InterPro and Pfam domain length was calculated per protein respectively by merging overlapping domains using their start and end positions in the protein. For each protein, the maximum total domain length out of Pfam and InterPro search was used as a metric. Missing values for all metrics were imputed with a zero except for e-value which were assigned a worst-case value, set just above the maximum observed e-value, because the absence of a hit indicates that no significant homolog was detected. Infinite log scale e-values were capped at the maximum finite −log10(e-value) for visualisation purpose.

### Predictors for ML

Different metrics generated by AlphaFold2, FoldSeek, InterProScan and PSAURON were explored and eventually four metrics were finalised as predictors in ML models: AlphaFold2 pLDDT > 80, FoldSeek Bitscore (Maximum), Total InterPro domain length, PSAURON In-frame score. Initial ML models configurations considered protein length (‘prot_length’) and AlphaFold2 predicted TM score (‘ptm’) and mean pLDDT as additional predictors but were later removed due to multicollinearity.

AlphaFold2 pLDDT > 80 represents the counts of AA residues with pLDDT score > 80 in the folded structure. We previously showed that pLDDT > 80 can be highly discriminative among folded protein structures as compared to other metrics like pTM or mean pLDDT as the latter can be greatly influenced by intrinsic disorder [9]. We used the maximum structural Bitscore out of FoldSeek protein structure search against the known proteins in PDB or in the SwissProt databases to assess the structural conservation. The FoldSeek search results against Swissprot proteins were filtered to exclude ‘Oryza sativa Japonica Group’ to remove any circular evidence. As a proxy of sequence completeness, we used the total length of InterPro/Pfam domains present in the protein sequence. We used the PSAURON in-frame score generated from the AA sequence of proteins to reflect the integrity of coding sequence.

### Max-absolute cumulative scores for scaling

To enable fair within-gene comparisons independent of gene-level differences in domain content, peptide length, or structural quality, predictors were scaled per gene group by the maximum absolute value observed within that group (max-abs scaling) and cumulative scores were generated per gene (Max score = 4).

From the initial dataset of 6,244 genes (DF1), 3,490 genes represented by only a single transcript were excluded (DF2), as ranking is only meaningful in the presence of alternative models. This included genes in which all transcripts shared identical scores (i.e., identical sequences with different identifiers). 39 genes with either zero or near zero values in the positive labelled genes were also excluded (DF3 and DF6). The max-absolute cumulative scores were used to assess this dataset (DF4) and filter out 438 genes which may generate misleading labels particularly in genes with considerable difference in scores of curated transcripts within the same gene having >1 curated transcripts (DF5). The resulting dataset DF7 showed much better AUC score for these metrics than the unfiltered set DF1. Therefore, the final dataset DF7 of 2,247 genes and 5,630 transcripts labelled either curated or non-curated was utilised for training models.

### Generation of ML Models

#### Logistic Regression ensemble

From the final dataset, 25 gene-level random train-test splits (70:30) were generated and a logistic regression model was trained on each split. Gene-level splitting was used to prevent data leakage, ensuring that all transcripts from a given gene appeared in either the training or the test set, but never both. Each model was trained with inverse-proportional class weighting to account for the imbalance between the labels.

Tidymodels for logistic regression with glmnet engine was used [35]. The values of penalty and mixture (alpha and lambda) were derived from logistic regression hyperparameter tuning on each split to find top configurations (penalty+mixture combination) that consistently identify most curated transcripts at rank 1 and most no. of matches if ranked by pLDDT_80 alone in the test data. All final logistic regression models used penalty = 0.00001, mixture = 0 values during training.

Median predicted probability of being labelled CT (curated transcript) was computed for all transcripts of each test set and were aggregated across all 25 models to give a prediction score (pred score). Gene models were then ranked within each gene group by descending pred score.

#### Random Forest

A single random forest model was trained on the first 70:30 gene-level split using 1,000 trees, with hyperparameters (‘mtry’, ‘min_n’) tuned via 10-fold cross-validation (3 repeats) over a grid search. Hyperparameters were chosen that consistently identified most curated transcripts at rank 1 and these best-performing configurations were selected and used to generate probability scores on the test partition.

Feature importance was assessed using permutation-based variable importance (VIP) for both model types.

#### Partial dependency profiles

Partial dependency profile was generated using simulated datasets and 4 predictors (n =30) in which one predictor at a time was varied across its range while the other three were held constant, and the predicted probabilities were recorded.

#### Evaluation of models

To evaluate the ML models, an evaluation set was created from the P1 set by excluding 928 genes present in the 25 train/test splits to ensure predictions were made only on completely unseen genes.

Predictions were generated on the evaluation set using the logistic regression ensemble. All the gene models within each gene of the evaluation set were ranked using the median probability (pred score, up to 2 decimal places). These outputs were categorised into tiered RAP-DB lists showing new high-confidence models and improved alternatives to existing RAP-DB models based on ranking of gene models. Detailed assessment was carried out using an in-house shiny app dashboard that plots each gene model for a gene and shows FoldSeek results showing alignment of query folded structure with the target PDB or AFSP protein structures.

### Manual curation

The gene models selected for a manual check at RAP-DB for a possible upgradation as AI assisted curation were visually inspected in Jbrowse using reads from RNAseq studies showing alignment supporting exon-intron structure of the gene model. The Jbrowse instance can be accessed at https://rapdb.dna.naro.go.jp.

### Alternative implementation using Protenix-mini

All non-redundant sequences from RAP-DB, RGAP and Gramene were collated into sequence groups per gene and Protenix-mini v0.5.0 (esm) was used to generate the protein structures. The Protein structure and sequence metrics for 11,0879 proteins from 68,915 genes were calculated like as done for Alphafold2 except pLDDT_80 where instead pLDDT_70 was calculated as counts of aa residues with pLDDT score > 70. This set was filtered to remove genes where all the transcripts for a gene have been marked as TE containing gene model by RGAP leading to a set of 54076 genes with 96016 proteins. GeneStructor logistic regression ensemble model was used to predict the median probability scores for each protein and rank the isoforms at each rice gene locus.

### Generative AI use

Claude (Anthropic; Claude Opus 5.5) was used to check the manuscript text for consistency, suggest literature and generate code for plotting the figures. All the results are derived from author’s own analyses. The analyses were designed and performed by authors. All the suggestions were reviewed and verified by the authors, who take full responsibility for the content of this manuscript.

## Data and Code availability

The code is available at https://github.com/PGB-LIV/GeneStructor. Associated data files and model have been submitted at Zenodo (https://doi.org/10.5281/zenodo.23880730). Gene_plotter for plotting gene models with pLDDT track and quick PDB visualisation is available at https://github.com/PGB-LIV/gene_plotter.

## Acknowledgement and Funding

We gratefully acknowledge funding from Wellcome Trust [302692/Z/23/Z] and BBSRC [BB/T015691/1] for supporting this work. We are thankful to HPC clusters of the Computational Biology Facility and Barkla platform of University of Liverpool for providing access.

---

**Table S1:** Proteome wide PSAURON in-frame scores in multiple species.

| **Species** | **Mean score** | **Proportion_above_0.5** | **Proportion_above_0.9** | **Source\*** |
|---|---|---|---|---|
| Arabidopsis | 0.933 | 0.953 | 0.866 | UniProt<sup>a</sup> |
| *C*. *elegans* | 0.942 | 0.964 | 0.875 | UniProt<sup>a</sup> |
| Human | 0.929 | 0.953 | 0.862 | UniProt<sup>a</sup> |
| Mouse | 0.940 | 0.965 | 0.877 | UniProt<sup>a</sup> |
| Rice | 0.729 | 0.738 | 0.604 | UniProt<sup>a</sup> |
| Rice (Gramene) | 0.831 | 0.850 | 0.708 | Gramene<sup>b</sup> |
| Rice (RAPDB) | 0.766 | 0.778 | 0.661 | RAP-DB<sup>b</sup> |
| Rice (RGAP) | 0.819 | 0.837 | 0.691 | RGAP<sup>b</sup> |
| Rice (merged GFF) | 0.739 | 0.748 | 0.602 | (RAP-DB + RGAP + Gramene)<sup>b</sup> |
| Yeast | 0.936 | 0.946 | 0.900 | UniProt<sup>a</sup> |

\* a: score of one protein per gene ; b : max score per gene

**Table S2:** Comparison of all metrics in the training dataset before and after filtering to remove genes with unreliable labels or with single transcripts.

| **Tool used** | **Metric** | **Before filtering** |  |  | **After filtering** |  |  |
|  |  | **p_value (Wilcoxon)** | **p_value (T-test)** | **ROC / AUC** | **p_value (Wilcoxon)** | **p_value (T-test)** | **ROC / AUC** |
|---|---|---|---|---|---|---|---|
| InterProScan | Total Domain Length | 1.44E-169 | 6.00E-130 | 0.679 | 0.00E+00 | 4.10e-322 | 0.813 |
| AlphaFold2 | pLDDT-80 (AF2) | 8.61E-166 | 5.27E-140 | 0.676 | 9.29e-320 | 0.00E+00 | 0.807 |
| FoldSeek | log-E-value SwissProt | 1.50E-223 | 6.33E-254 | 0.704 | 1.18e-319 | 0.00E+00 | 0.807 |
| FoldSeek | Max Bitscore | 3.44E-198 | 2.30E-236 | 0.692 | 4.45E-281 | 2.37E-301 | 0.787 |
| FoldSeek | Bitscore SwissProt | 2.97E-197 | 1.05E-233 | 0.692 | 3.91E-279 | 7.60E-299 | 0.786 |
| FoldSeek | log-E-value PDB | 1.11E-126 | 1.35E-150 | 0.652 | 3.57E-212 | 5.27E-247 | 0.748 |
| FoldSeek | Bitscore PDB | 4.92E-138 | 1.20E-167 | 0.659 | 1.37E-209 | 1.34E-220 | 0.746 |
| FoldSeek | Alignment TM-score PDB | 9.47E-102 | 3.24E-99 | 0.636 | 2.01E-95 | 2.21E-112 | 0.665 |
| FoldSeek | LDDT PDB | 6.18E-71 | 1.45E-80 | 0.613 | 4.36E-64 | 5.28E-99 | 0.635 |
| FoldSeek | LDDT SwissProt | 1.53E-82 | 2.84E-94 | 0.623 | 7.30E-47 | 1.85E-94 | 0.615 |
| AlphaFold2 | pTM | 1.17E-65 | 1.46E-63 | 0.61 | 1.92E-41 | 7.22E-47 | 0.608 |
| FoldSeek | Alignment TM-score SwissProt | 1.16E-31 | 4.20E-44 | 0.575 | 1.88E-23 | 9.52E-42 | 0.58 |
| AlphaFold2 | Mean pLDDT | 1.23E-36 | 7.65E-36 | 0.582 | 1.18E-19 | 4.75E-23 | 0.573 |
| PSAURON | In-frame Score | 1.10E-17 | 1.71E-38 | 0.556 | 1.06E-10 | 1.10E-56 | 0.552 |

