## Supplementary figures for "GeneStructor: Application of protein structural modelling and machine learning for refining gene structures"

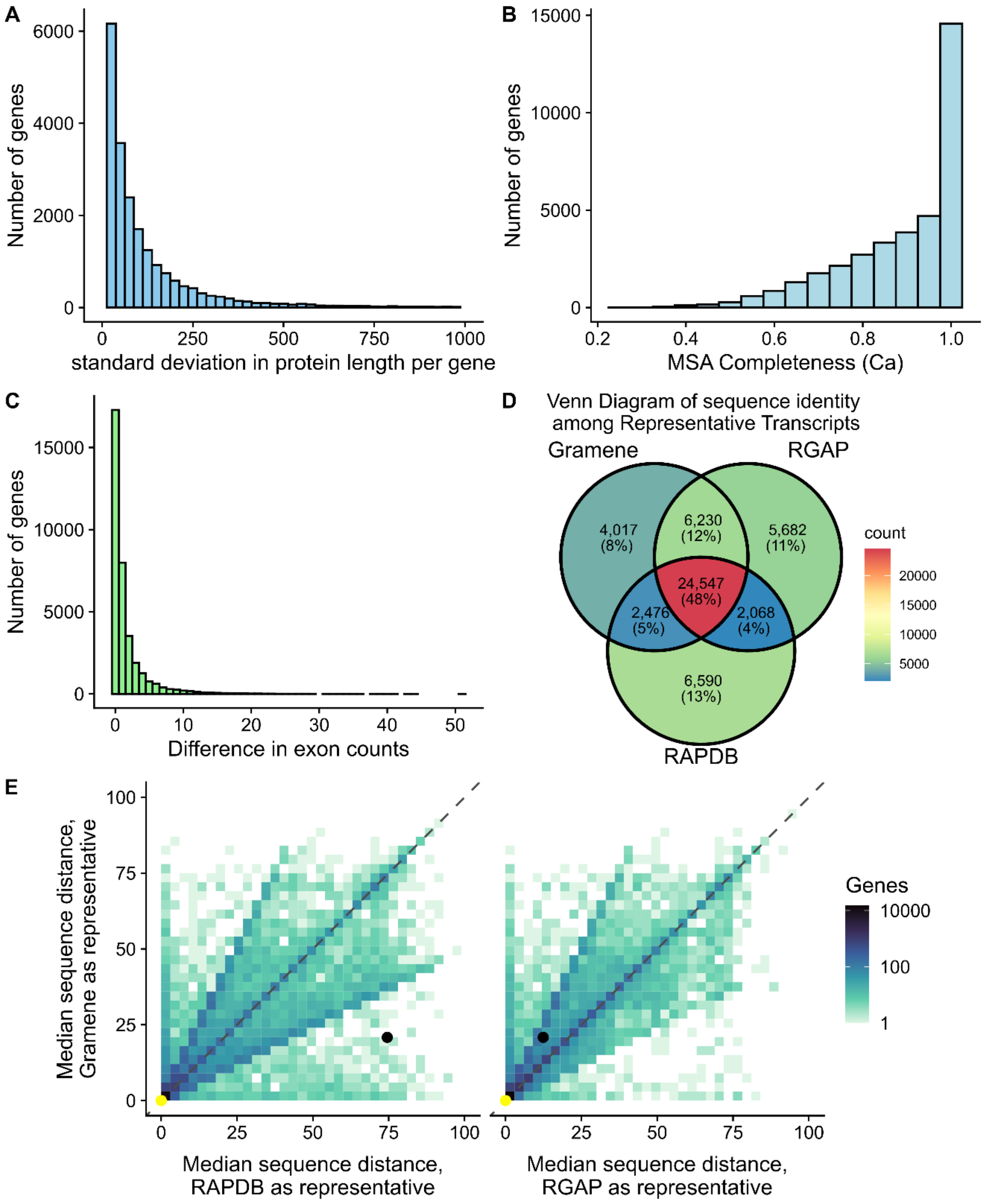


Supplementary figure S1. The plots show difference in protein isoforms at each merged gene locus through A) the standard deviation in protein length, B) Multiple sequence alignment (MSA) completeness (Ca) and C) difference in exon counts in gene models. D) Venn diagram comparison among representative transcripts from each annotation set based on matching sequence identity. E) Median sequence distance using a representative transcript for pairwise comparisons among Gramene vs RAPDB and Gramene vs RGAP are plotted as bins. Two example genes and the median distance from database specific representative transcript is shown as black (Os07g0563000) and yellow (Os01g0101800) points.

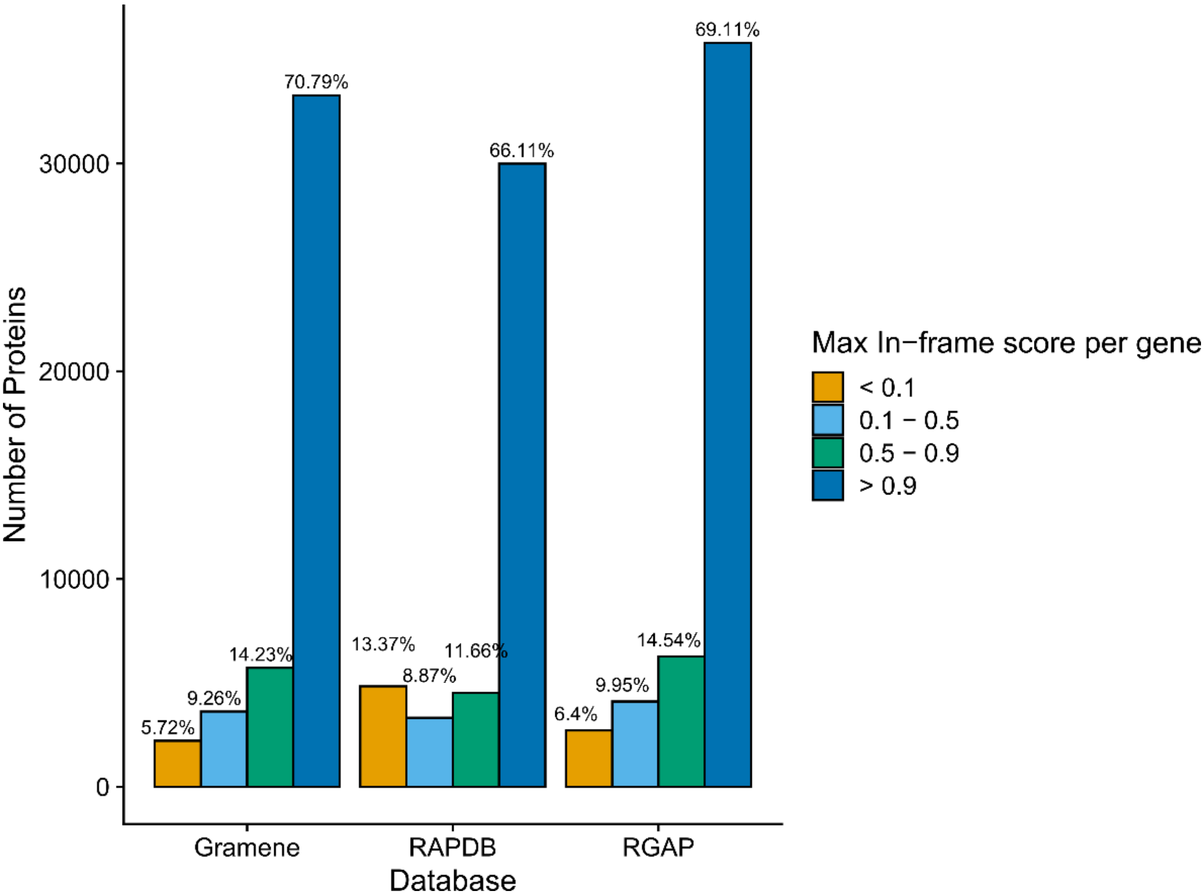


Supplementary figure S2. Assessment of protein sequences in different rice annotations using PSAURON in-frame score.

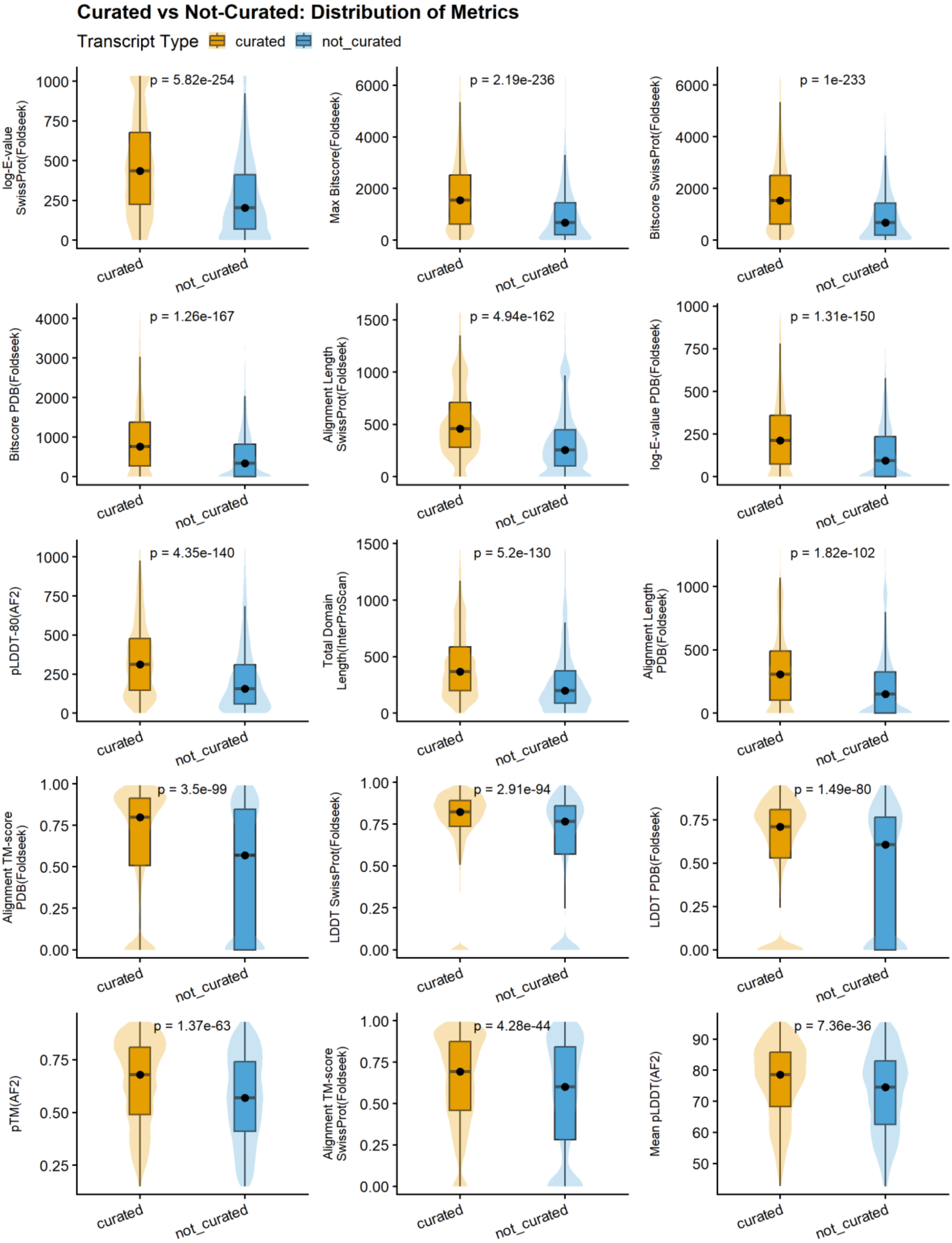


Supplementary Figure S3. Comparison between CTs and NCTs based on various structural and structure conservation metrics. The plots show values between $1^{st}$ and $99^{th}$ percentile. The significance of difference between curated and non-curated gene model is shown by the T-test P-value.

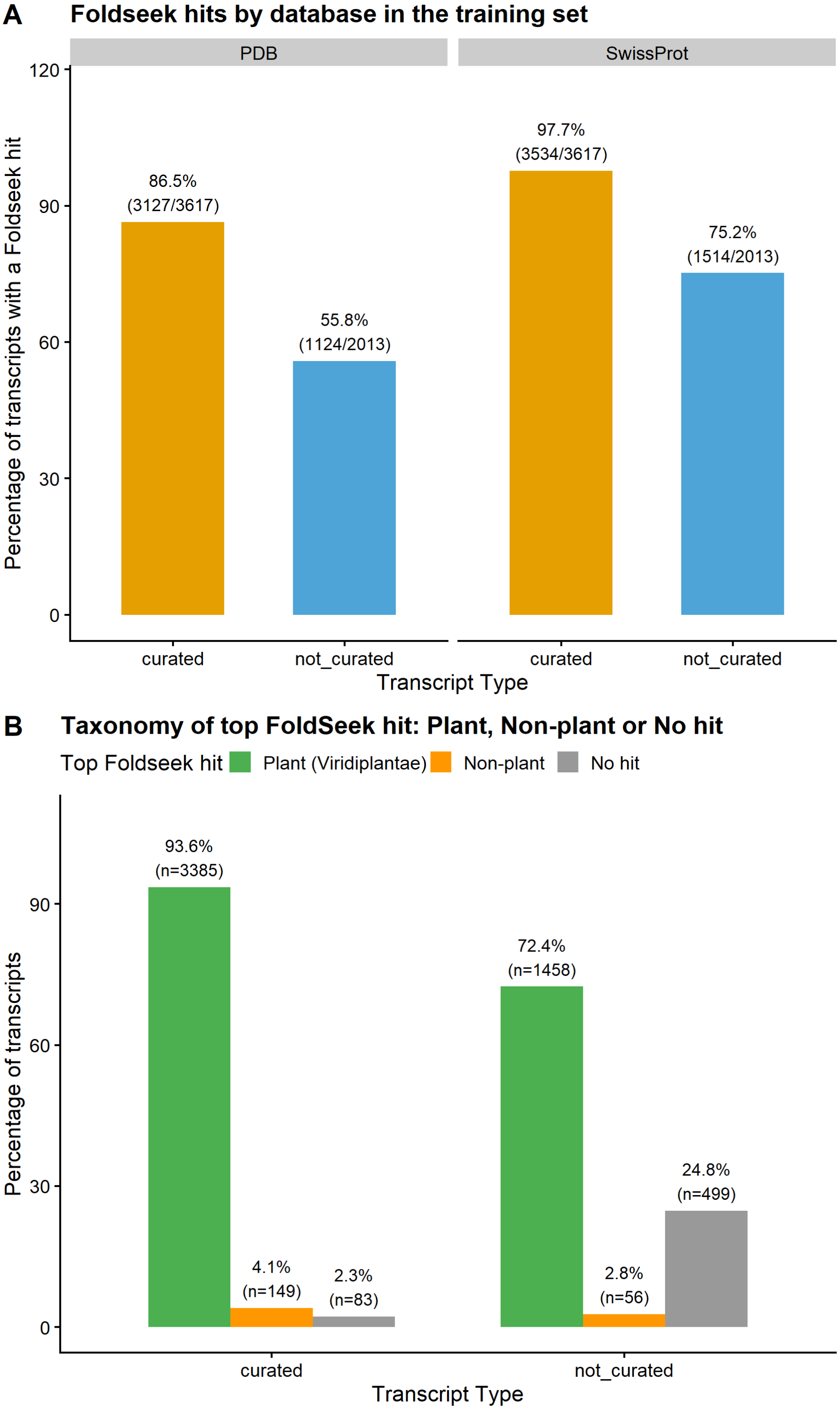


Supplementary figure S4. Foldseek search results of proteins in the training dataset. A) The plot shows percentage of hits arising from foldseek search of structures from CT and NCTs. B) The plot shows the taxonomic comparison of the top Foldseek hit of the protein structure encoded by CT and NCT in the SwissProt database. The Y-axis shows percentage of transcripts that have their protein structure significantly align to a structure from the plant or from non-plant kingdom or have no hits to any existing protein structure in SwissProt.

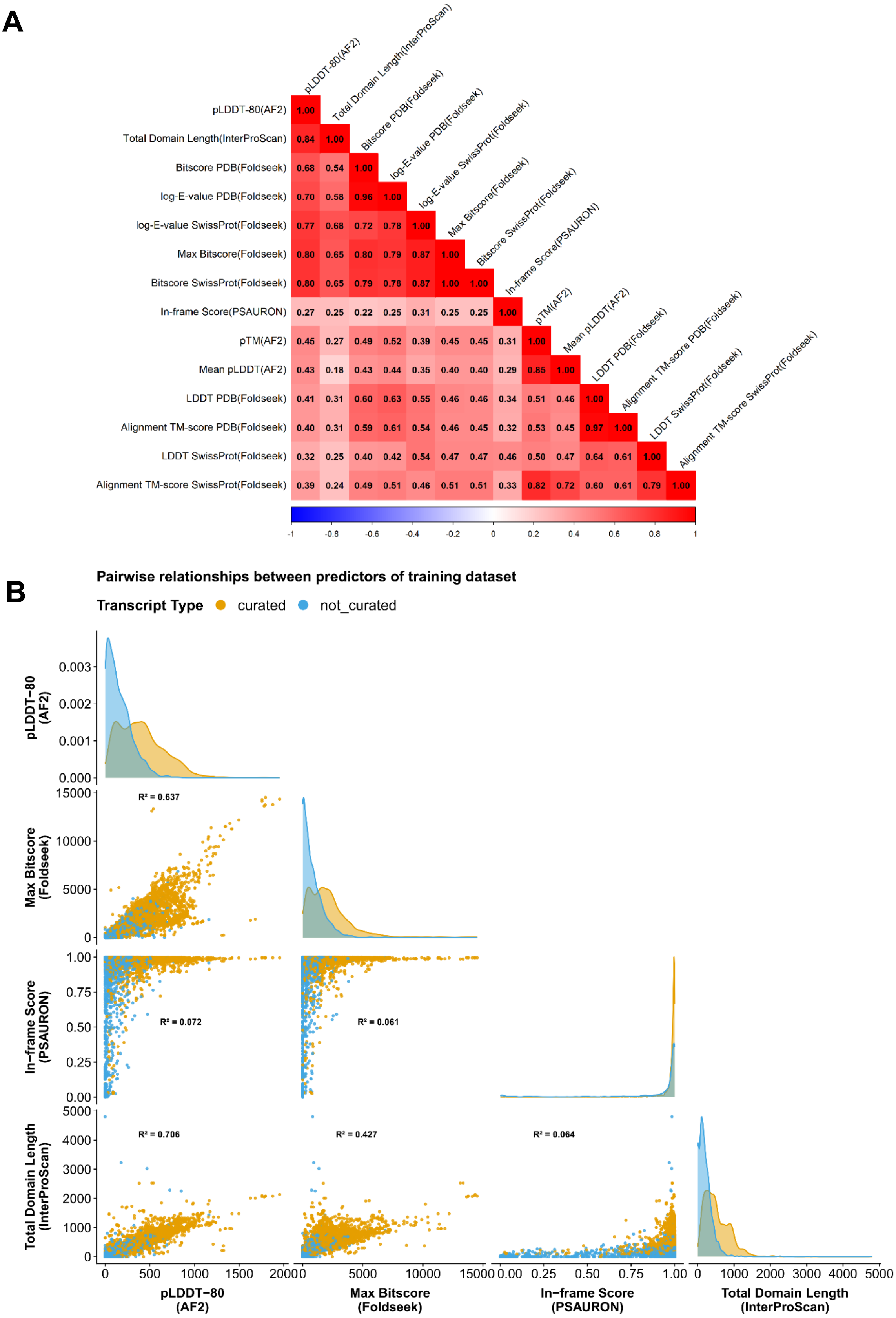


Supplementary figure S5. Correlation among metrics generated from protein sequence and structure in the training dataset. A) The correlation plot showing Pearson correlation coefficient values for all the metrics in the final training dataset. B) The pair plot shows pLDDT-80 score from Alphafold2, Maximum Bitscore from Foldseek, In-frame score generated by PSAURON , Total length calculated from all InterPro domains present in each protein sequence and their distribution with respect to each other. The values from curated and non-curated gene models are represented by golden and blue color, respectively.

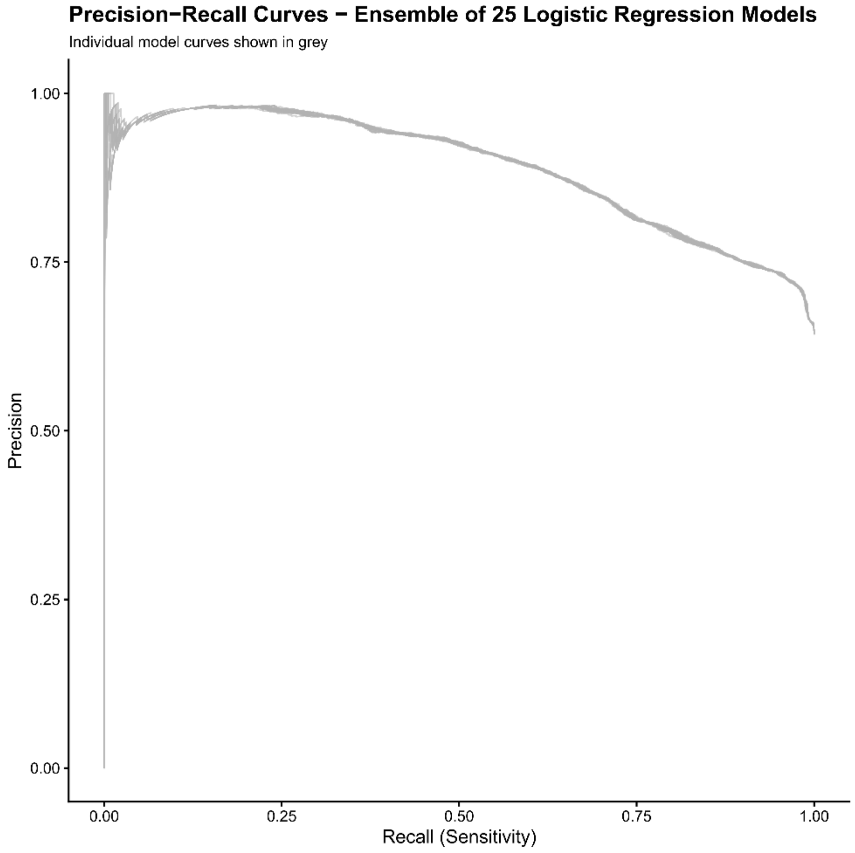


Supplementary figure S6. Precision-recall curves for 25 logistic regression models.

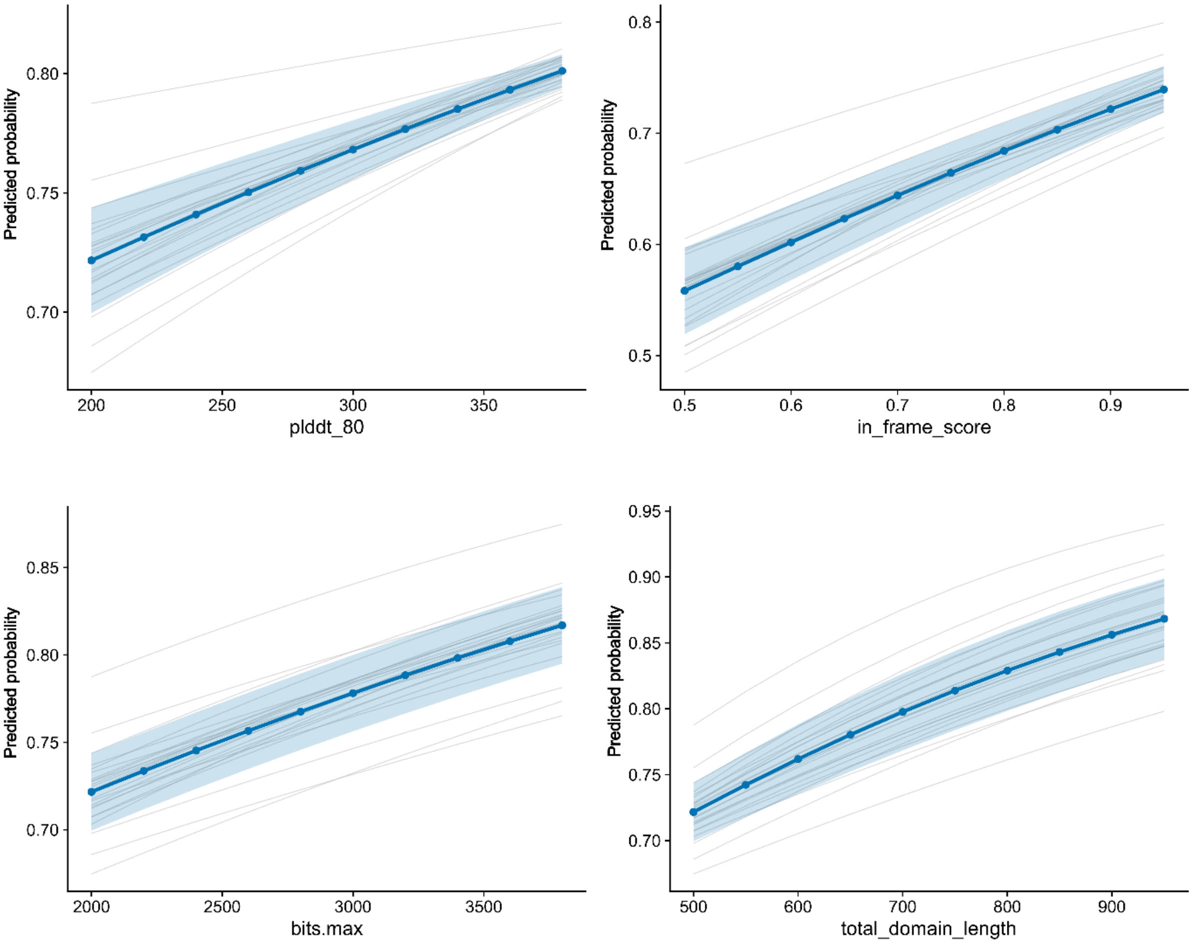


Supplementary figure S7. Partial dependency plots using simulated datasets with only one changing predictor at a time and predictions made using ensemble regression classifier.

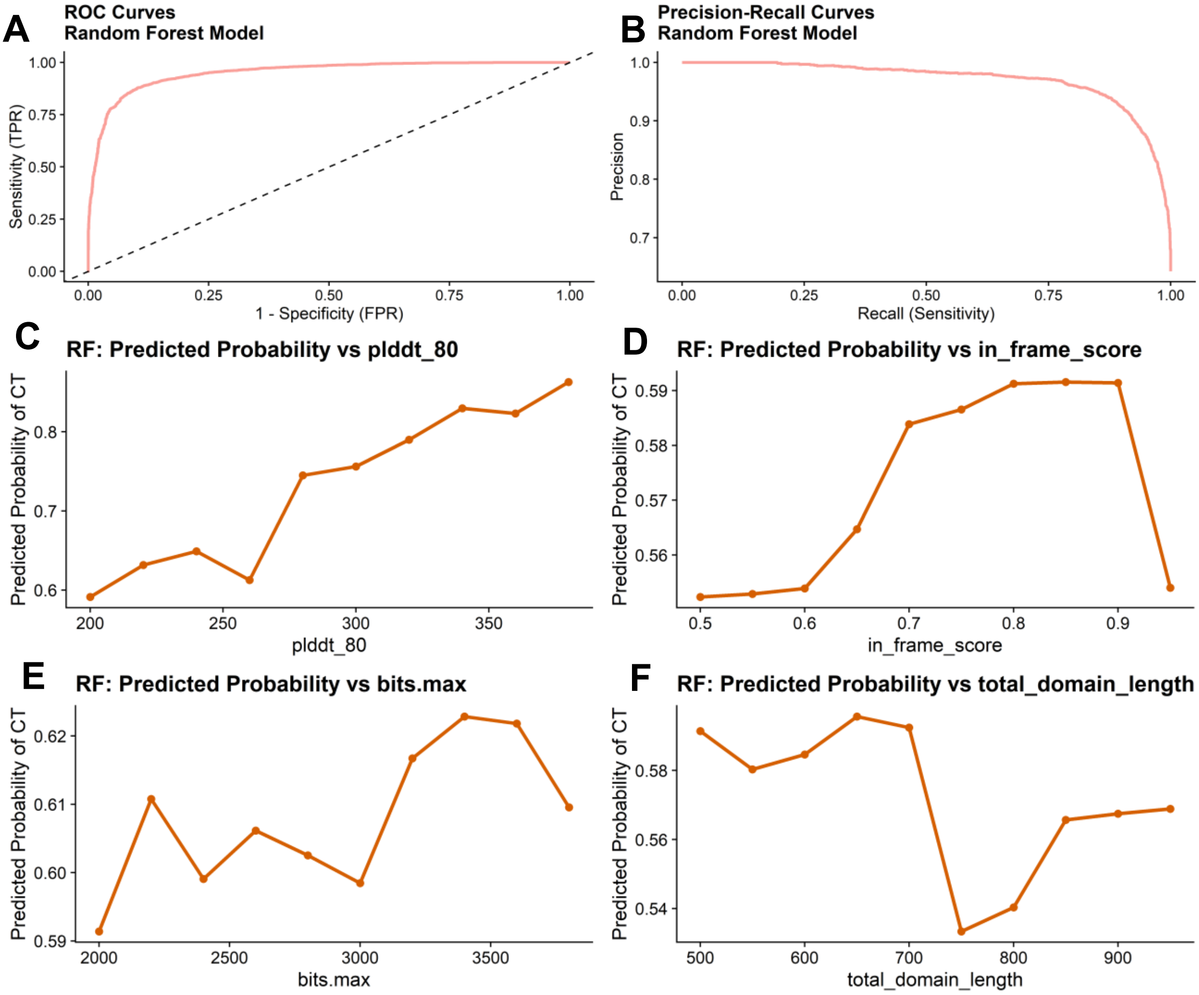


Supplementary figure S8. Evaluation of Random Forest model generated from same dataset as logistic regression models. The plot in A) shows ROC curve and B) Precision-recall curve for the RF model. (C-F) The plots show partial dependency plots using simulated datasets with only one changing predictor at a time and predictions made using the RF model.

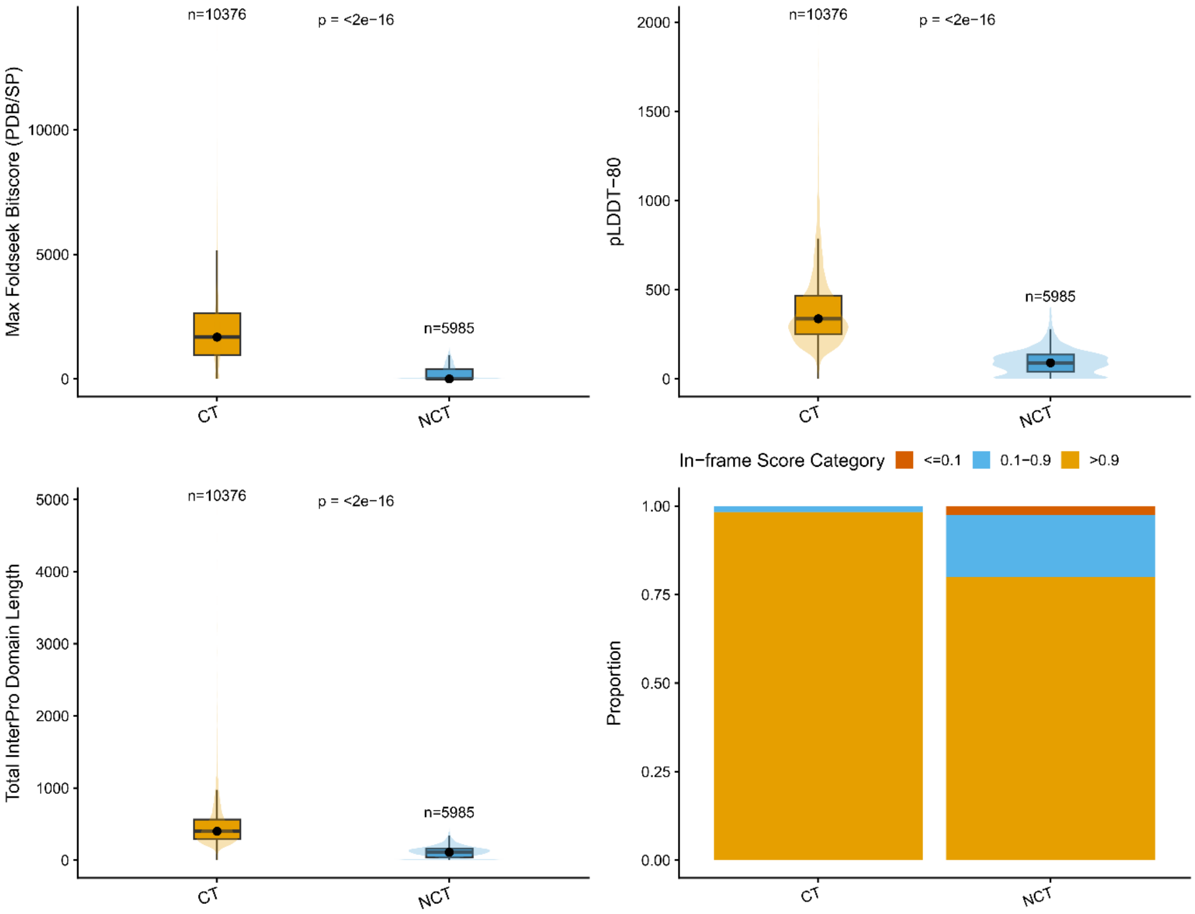


Supplementary figure S9. The plots show comparison of different metrics associated with the folded protein structures encoded by transcripts in P1 dataset and proteins classified as either CT (pred score > 0.5) or NCT (pred score < 0.5) by the ensemble logistic regression classifier.

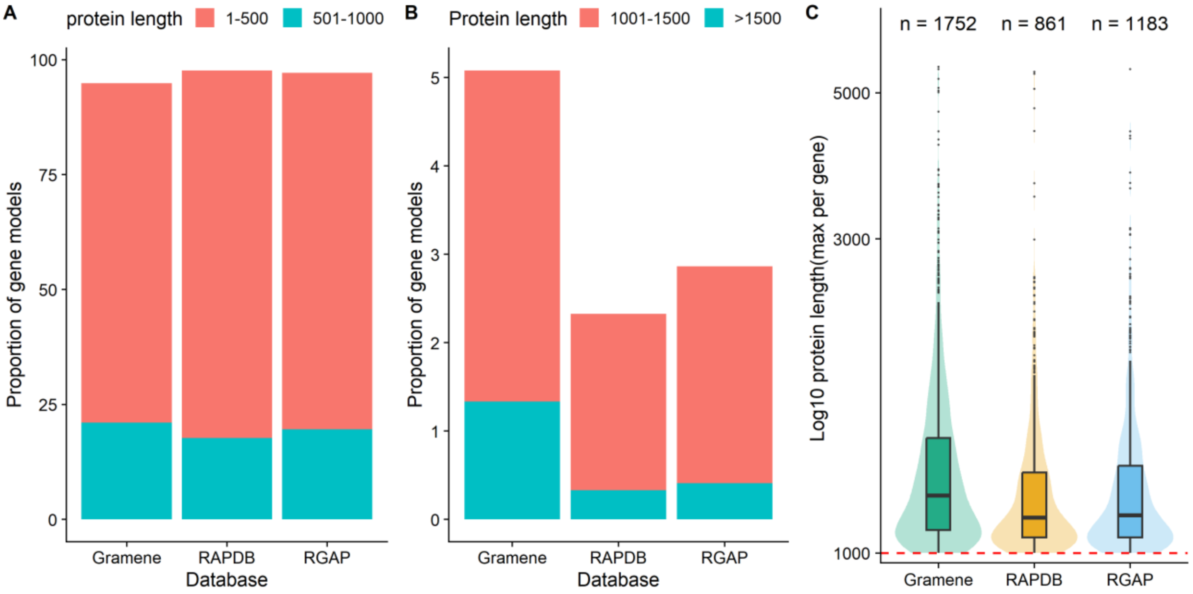


Supplementary figure S10. Comparison of total protein lengths from multiple databases in merged annotation. A) The plot shows proportions of gene models among total set of gene models with number of amino acids < 1000 in individual databases. B) The plot shows proportions of gene models with number of amino acids > 1000 in individual databases. C) The plot shows maximum protein length per gene with gene models from individual databases filtered for those with number of amino acids > 1000. The number of genes is shown as text label at the top.

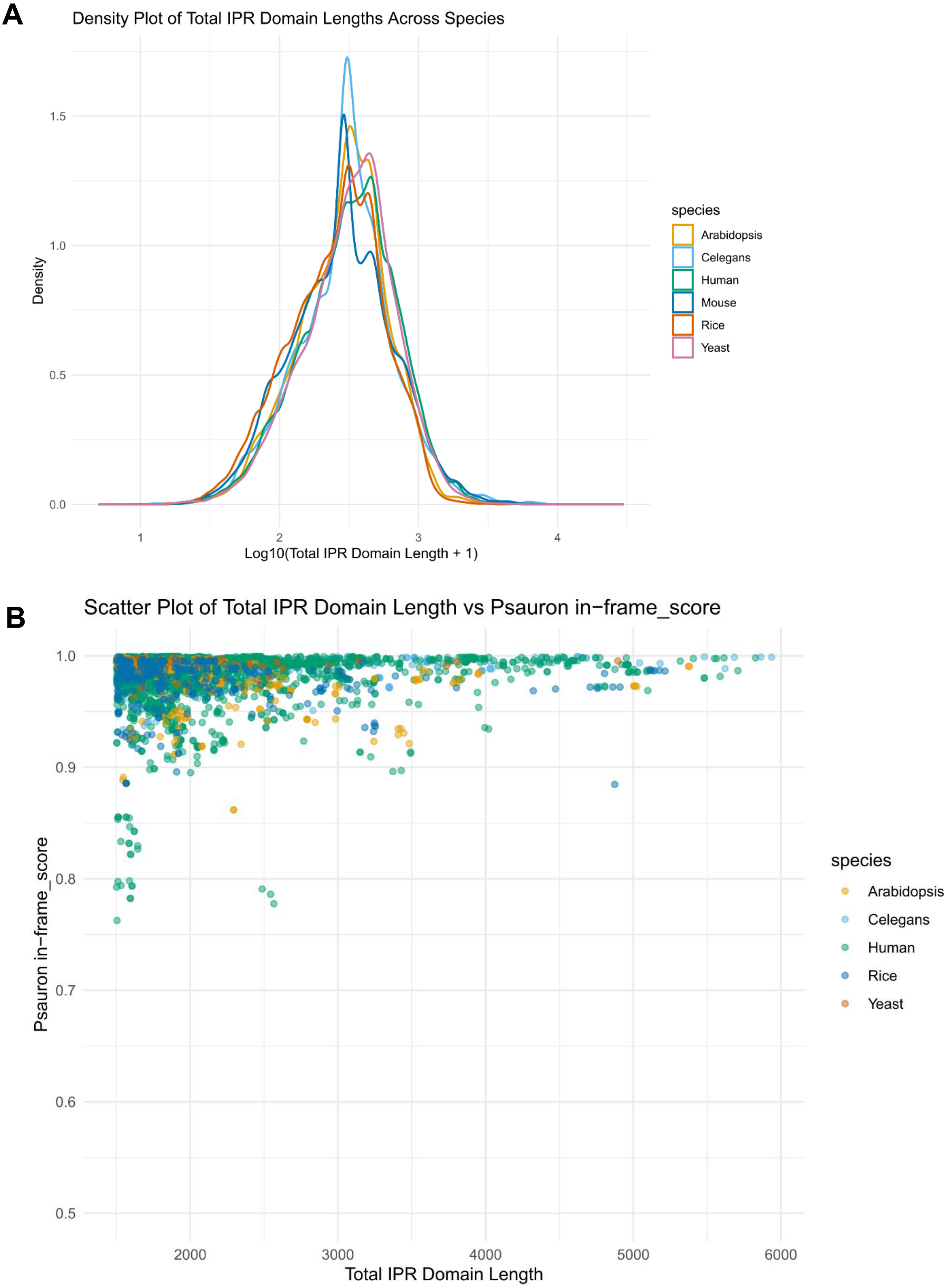


Supplementary figure S11. A) Density plot of total InterPro domain lengths per protein sequence in indicated species. B) Plot showing total InterPro domain length against PSAURON In frame score for gene models with protein sequence > 1500 aa in indicated species.

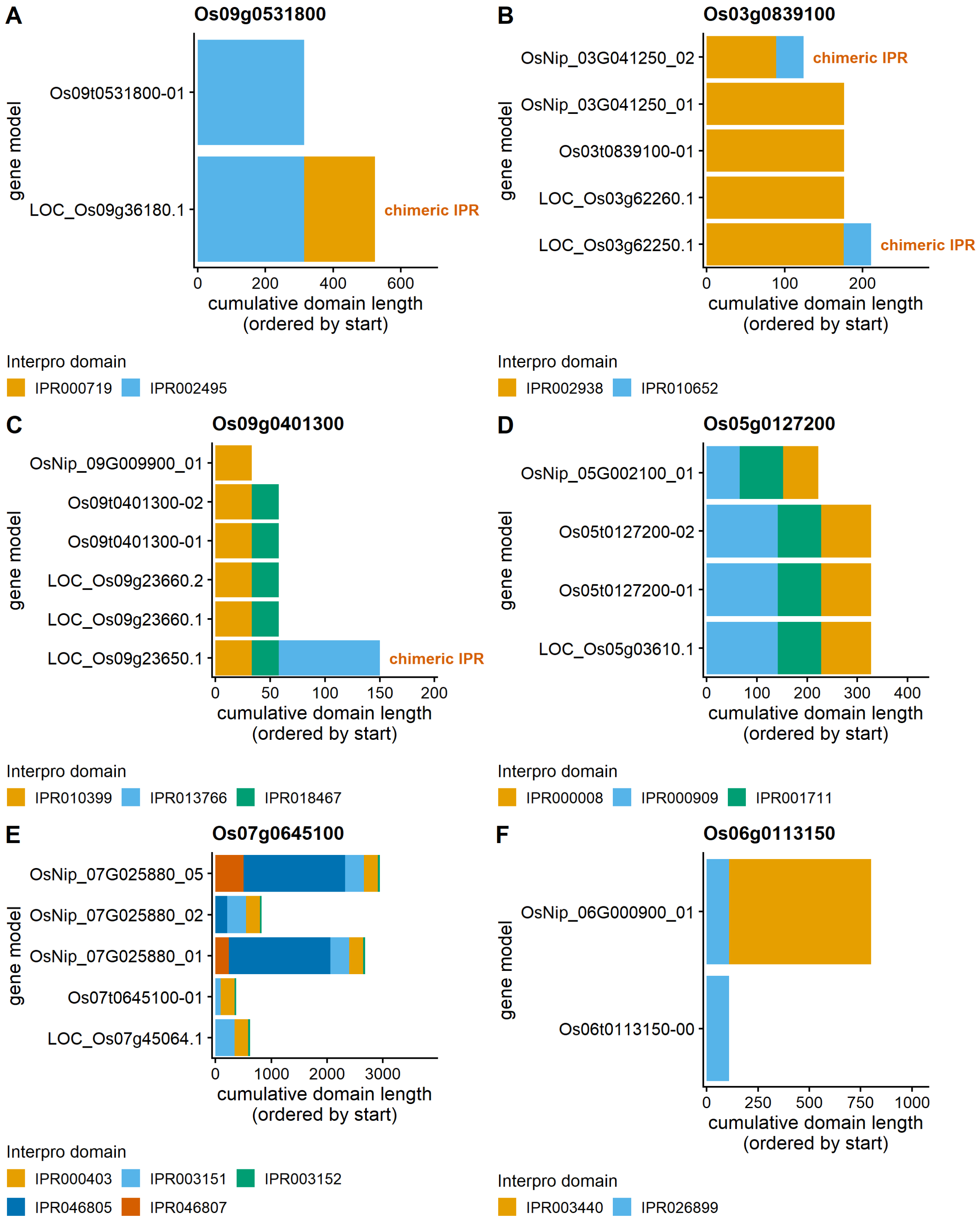


Supplementary figure S12. Some examples of genes where the top ranked isoform has no or little evidence of co-occurring InterPro domains in same protein (A-C) and some proteins where genuine co-occurring domains are present in a long gene model ranked 1 by GeneStructor.

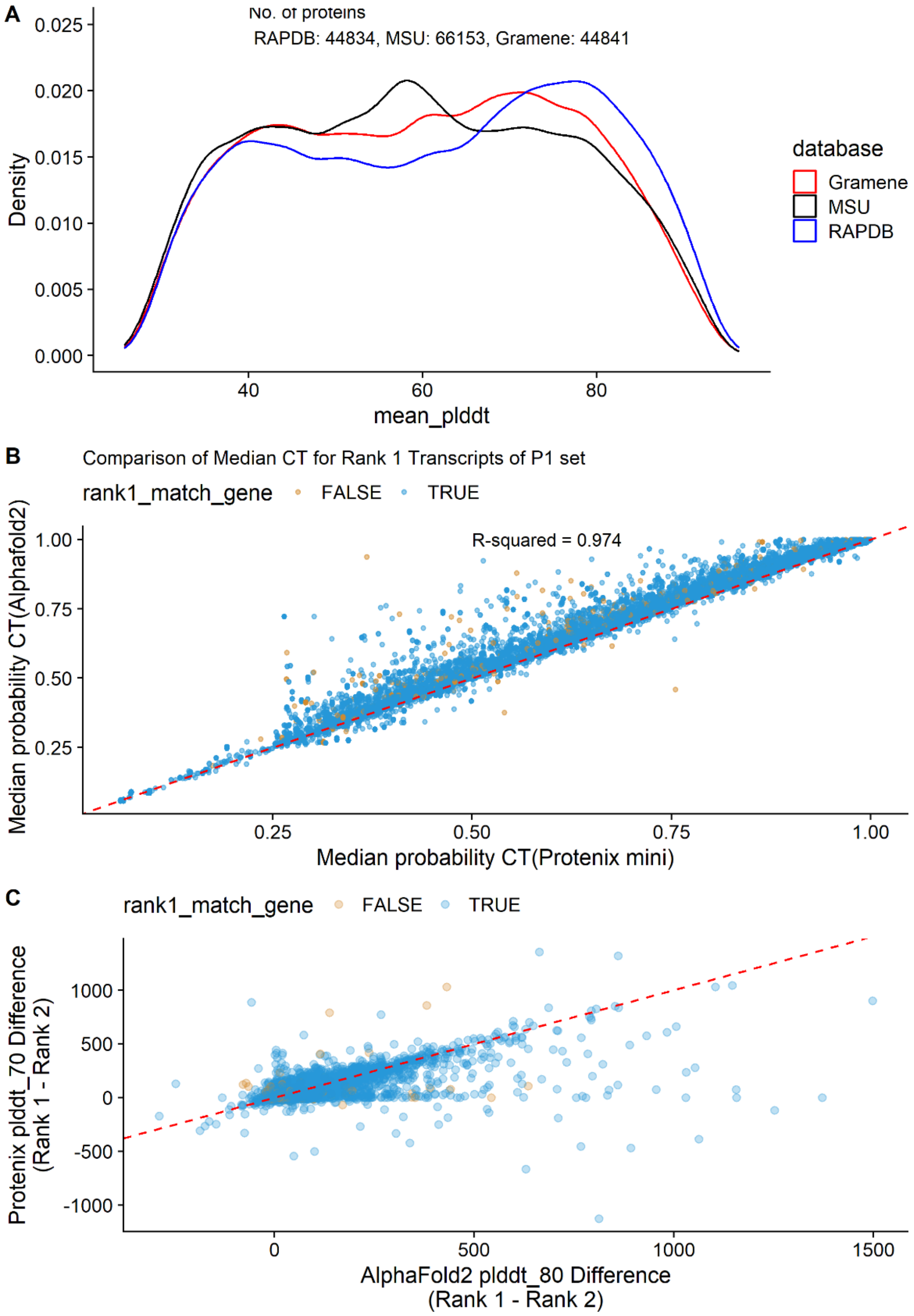


Supplementary figure S13. A) Distribution of mean pLDDT scores of proteins encoded by multiple transcripts from different databases at ~68k gene loci in the merged GFF. B) Comparison of Probability scores from classifier using AlphaFold2 vs Protenix-mini as the source. C) Comparison of differences between pLDDT_70 counts of transcripts ranked =1 and ranked =2 using Protenix-mini as the source vs pLDDT_80 counts using AlphaFold2 as the source.

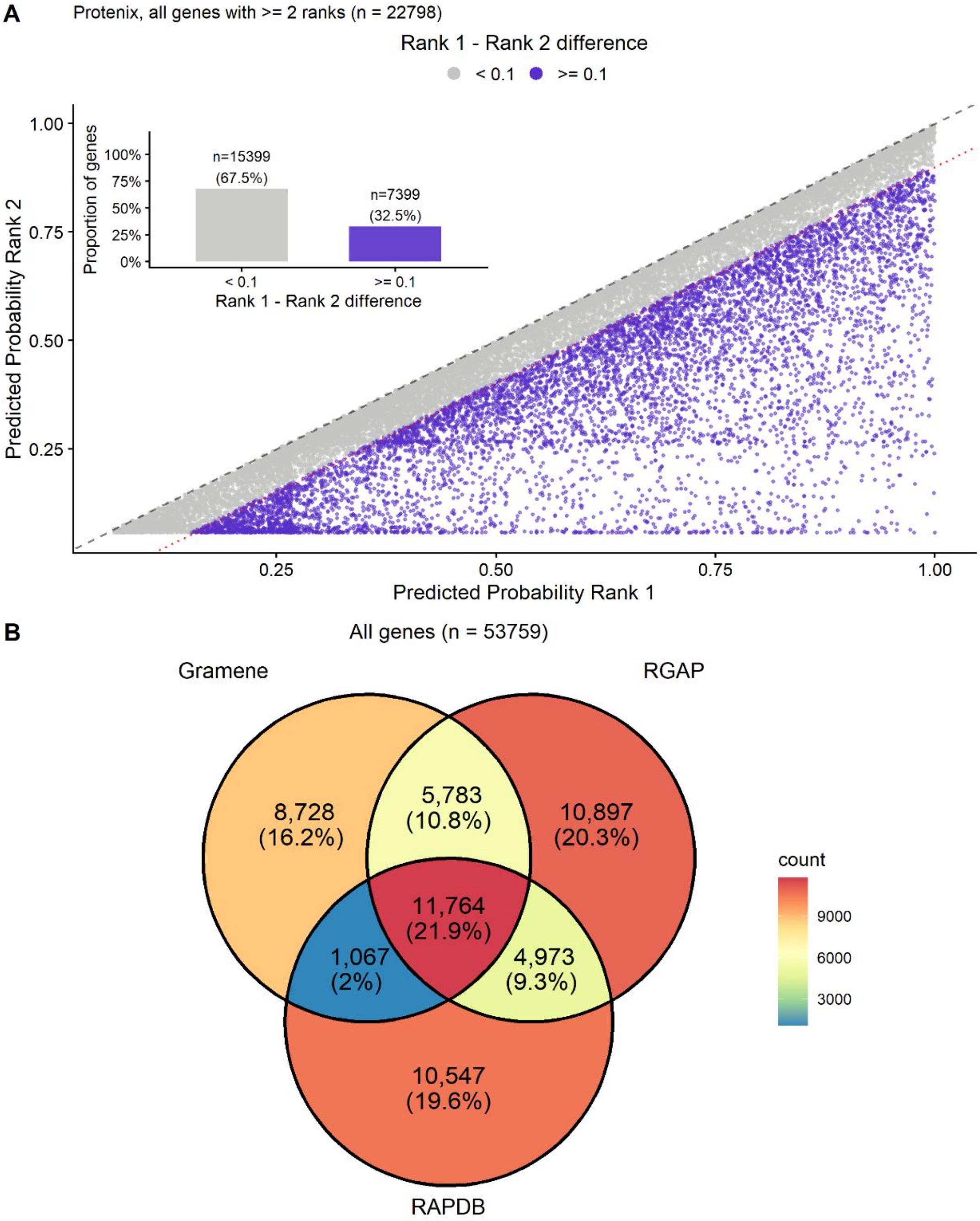


Supplementary figure S14. Analysis of all rice proteins using Protenix-mini based GeneStructor workflow. A) The plot shows genes where gene model ranked 1 differs from gene model ranked 2 by a probability score > 0.1. The genes with small differences (< 0.1) and larger difference (> 0.1) are coloured grey and blue, respectively. The number and proportion of genes is shown in inset. B) Counts of protein isoforms ranked 1 from each database excluding TE annotated gene models.
